# DeepFusion3D: A Noise-Aware Multimodal Deep Learning Framework for Detection of Transitions between States in 3D Single-Particle Tracking

**DOI:** 10.64898/2026.12.12.773559

**Authors:** Jagriti Chatterjee, Subhojyoti Chatterjee, Sepehr Alaeen, Ryan Berwick, Martin Gruebele, Christy F. Landes

## Abstract

Single-particle tracking (SPT) enables direct observation of molecular motion, but identifying transitions between motion types in noisy 3D trajectories remains challenging. Here we introduce DeepFusion3D, a noise-aware, multimodal deep learning framework that infers two-state switching kinetics directly from noisy 3D trajectories by fusing 3D voxel occupancy maps with 2D density projections through a shared recurrent backbone. On simulated two-state switching, the framework recovers transitions with 90% accuracy for a fold↔unfold and 91% for a normal-to-confined diffusion (ND↔CD) switching model under realistic motion-blur and localization noise. Applied to two experimental systems, DeepFusion3D resolves per-state transition rates and within-state diffusion across two distinct kinetic regimes for diffusion in a polymer brush and diffusion during conformational transitions. DeepFusion3D thus provides an interpretable platform for quantifying switching dynamics in 3D SPT experiments.

## 1. Introduction

Many complex biophysical processes have dynamics that introduce correlation into biomolecular trajectories, such as reaction–diffusion processes. Single-particle tracking (SPT) has progressed to nanometer-precision, enabling millisecond-resolved observation of individual molecules and allowing quantitative characterization of diffusion and conformational dynamics in such complex time-dependent processes (1, 2). SPT resolves individual trajectories and links molecular structure directly to dynamic behavior (3, 4), revealing mechanisms of receptor–ligand interactions, protein mobility and organization, and intracellular transport (5). Single-molecule Förster resonance energy transfer (FRET) has been used to probe DNA and RNA hairpin folding–unfolding by reporting on distance changes between donor and acceptor labels (6, 7). Conformational switching can in principle also appear as a shift in diffusivity when the hydrodynamic radius of the molecule changes with state, although this has been demonstrated primarily for protein–DNA interactions and surface-adsorbed polymers rather than for nucleic-acid folding itself (8, 9). In nanomaterials and interfacial chemistry, SPT enables direct observation of adsorption, desorption, and surface diffusion, providing insight into molecular recognition, catalysis, and nanoparticle assembly (10, 11, 12). The advent of MINFLUX nanoscopy has pushed SPT into a regime of 0.1–1 ms sampling with nanometer precision in two or three dimensions, resolving motion of individual molecules (13–15). More broadly, Point Spread Function (PSF)-engineering approaches such as double-helix, astigmatic, and tetrapod PSF extend single-molecule localization into the axial dimension. These methods enable 3D trajectory reconstruction over micrometer depths, establishing 3D SPT as the relevant regime for resolving molecular kinetics (16–19).

Extracting physical kinetics from 3D SPT data remains difficult for a range of reasons. Experimental trajectories are typically noisy, short, heterogeneous in time, and limited in number (20–22). A central challenge is *motion-mode switching*, where analytes transition between canonical regimes such as normal diffusion, directed motion, and confined diffusion (23–26). Time-dependent mixtures of these modes produce behaviors that appear anomalous under standard ensemble summaries, even when the underlying mechanism is a discrete state change. Switch detection and pre-/post-state assignment are further hindered by localization uncertainty, finite-exposure motion blur, and limited experimental sampling rates (27, 28, 29). These effects broaden displacement statistics and can hide short-lived transitions (30, 31). As a result, identifying dynamic state changes and translating them into interpretable kinetic parameters remains an open problem in trajectory-based analysis.

A range of computational approaches has been proposed to address this gap. Variational Bayesian methods such as vbSPT and its noise-aware extension vbSPTu segment trajectories into discrete diffusive states, but typically assume piecewise-constant diffusivity and can struggle with brief, irregular transitions (32, 33, 34). Other Bayesian frameworks such as NOBIAS incorporate prior information yet often rely on hand-crafted features and may be difficult to scale to heterogeneous, high-noise datasets (35). Related model-based approaches such as Spot-On fit analytical kinetic models to displacement distributions to recover bound and free populations together with their diffusion coefficients but presume a fixed number of states and are formulated for two-dimensional trajectories (36). Deep-learning methods have also been used to classify diffusion modes and infer diffusion coefficients directly from individual trajectories (26, 37–41). In our previous work (42), we advanced 3D SPT analysis through optimized feature selection and hyperparameter tuning for motion-state classification. However, that pipeline relied on pre-computed statistical descriptors and did not explicitly encode chemically or biophysically meaningful switching processes (43, 44).

Here we introduce *DeepFusion3D*, a noise-aware, physics-grounded deep-learning framework(45, 46, 47) designed to infer switching kinetics directly from 3D SPT trajectories. DeepFusion3D integrates stochastic simulations of two-state switching (for example, folding–unfolding and adsorption–desorption) with distinct state-dependent diffusivities (*D*_0_,*D*_1_) and multimodal neural representations built from measured, noise-corrupted coordinates. Trajectories are encoded into 3D voxel occupancy maps(48) and 2D density projections that capture volumetric confinement, anisotropy, and planar motion. During training, we enforce measurement realism by adding finite-exposure motion blur (implemented by sub-step averaging within each frame) and localization uncertainty sampled from experimentally plausible precision ranges. This ensures that performance reflects conditions encountered in experiments. The network uses a shared recurrent backbone to learn time-dependent signatures of switching and produces both discrete state predictions and a continuous exchange-rate estimate, enabling a direct, physically interpretable link between trajectory statistics and underlying kinetics. DeepFusion3D is then applied to identify transitions in two different types of experimental trajectories: 2D trajectories of dye-labeled RNA in glycerol and 3D trajectories of dye transport in a polymer brush.

### Simulation Framework

The simulation framework was developed to generate clean, noise-free 3D SPT trajectories with explicitly controlled stochastic kinetics. The model was trained with trajectories simulated in continuous 3D space with fixed temporal resolution Δ*t* = 5 × 10⁻⁴ s, and total lengths randomly sampled between 512 and 4096 frames. Diffusion coefficients were sampled log-uniformly over 0.005–20 μm²/s, a range chosen to span hydrodynamic radii of 0.6–20 nm and relative viscosities of 1–12× water via the Stokes–Einstein relation:(49)

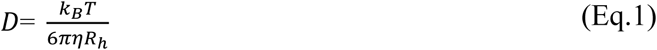

encompassing typical biomolecular and crowded-solvent conditions. Log-uniform sampling was used because D spans nearly four orders of magnitude; uniform sampling would over-represent fast diffusers and under-sample the slow regime. These clean trajectories serve as a methodological baseline. Without localization uncertainty and motion blur, this simulation allows us to isolate whether the network can learn the underlying switching physics from ideal data before measurement realism is introduced. Performance on clean data thus establishes an upper-bound reference and disentangles maximal model capacity from measurement-induced degradation.

Simple normal diffusion (ND) was included as a baseline, but the primary focus was on dynamic two-state processes that generate temporal heterogeneity. These are switching between a more compact and a more extended conformation with different normal diffusion coefficients (fold↔unfold), and switching between an unbound state undergoing normal diffusion and a bound state undergoing confined diffusion (ND↔CD) (Figure 1). The voxel encoding captures volumetric confinement geometry and time-resolved spatial occupancy, while the kernel density estimation (KDE) projections emphasize planar anisotropy and directional bias. Voxels in principle encode all spatial information but are sparse and high-dimensional; KDE projections make planar density explicit at much higher signal-to-noise. Together, the two representations provide complementary spatio–temporal signatures that distinguish ND, fold↔unfold, and ND↔CD regimes under both clean and realistic noise conditions.

**Figure 1:**
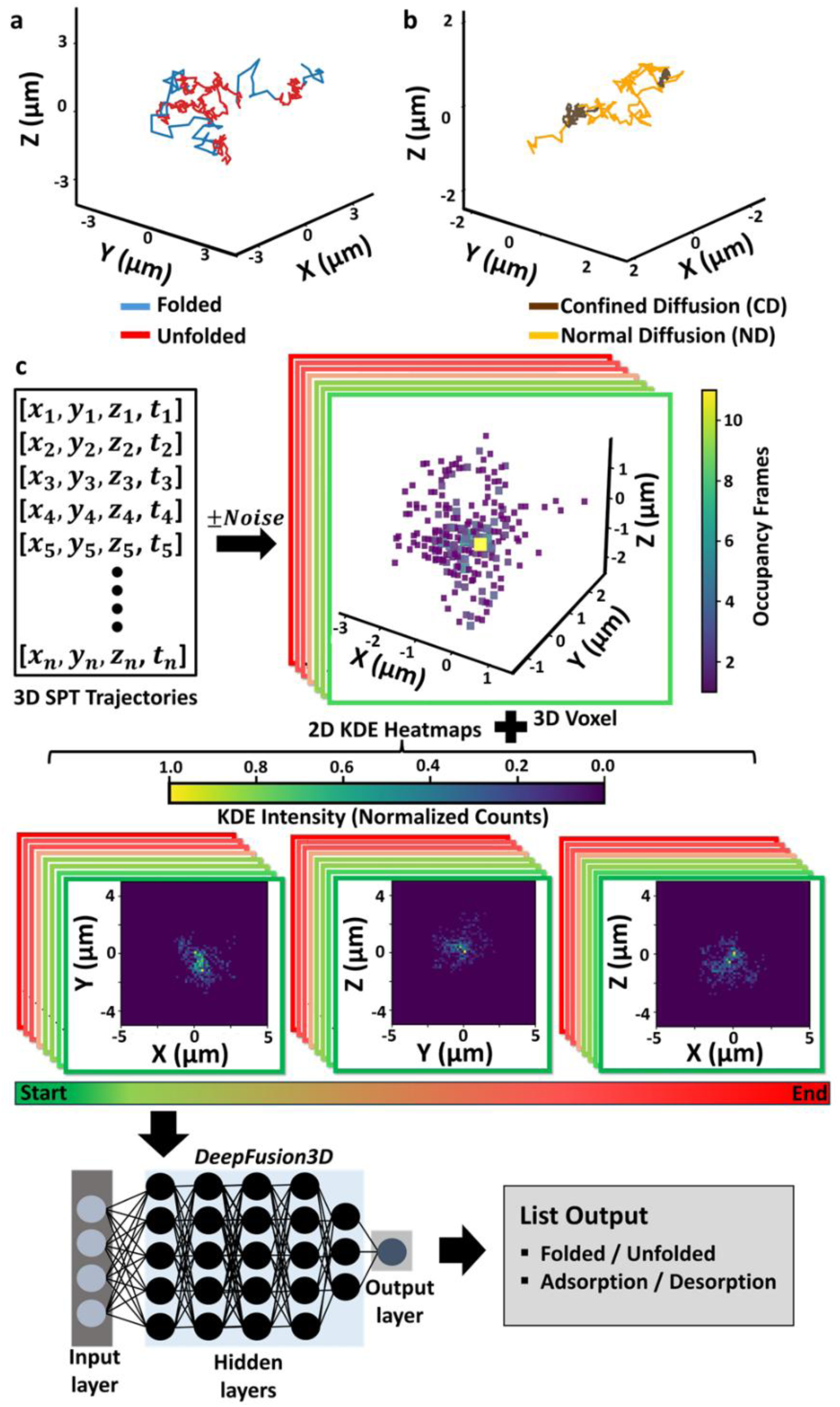
DeepFusion3D converts raw 3D single-particle trajectories into multimodal voxel + KDE representations to classify folded/unfolded, adsorption/desorption. (a) Representative 3D trajectories exhibiting conformational switching behavior, with regions corresponding to folding and unfolding states. (b) Example 3D trajectories illustrating distinct diffusion regimes normal diffusion (ND) and confined diffusion (CD). (c) Overview of the DeepFusion3D input pipeline: each 3D trajectory [*x*, *y*, *z*, *t*]is transformed into time-binned 2D KDE heatmaps (XY, YZ, XZ projections) and a 3D occupancy voxel grid, preserving both spatial structure and temporal evolution (start → end). These multimodal inputs are fed into the DeepFusion3D network to produce multitask predictions: state classification (adsorption/desorption; folding/unfolding) and a continuous exchange-rate estimate.

To ensure kinetic observability within each 512-frame analysis window, transition rates were generated through the following sequence. First, both forward and reverse rate constants *k*_01_ and *k*_10_ were independently sampled from log-uniform priors (1–25 s⁻¹ for fold↔unfold; the ND↔CD process uses a wider 1–30 s⁻¹ prior, see below), a choice that spans the slow-to-fast switching regimes of interest while equally representing each decade. Second, given the fixed temporal resolution *Δt* = 5 × 10⁻⁴ s and the window length of 512 frames, the window duration was computed as *t*_win_=512*Δt* Third, the expected number of switches within that window was evaluated as

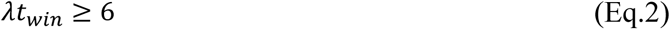

Where *λ* is the stationary switching intensity of a two-state continuous-time Markov process.

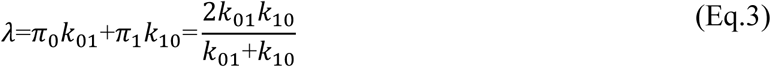

If the constraint was not satisfied, *k*_01_ and *k*_10_ were resampled until at least six expected switching events fell within the window. A minimum of 6 expected switches was chosen to ensure sufficient dwell-time statistics for reliable rate estimation within a single 512-frame window. Fewer switches produce unstable MLE estimates, because too few observed transitions cannot sample the exponential dwell-time distribution accurately. In preliminary tests, windows with fewer than four observed switches yielded rate estimates with greater than 50% error relative to ground truth. This provides a constraint on the length of experimental tracks that should be collected as model input.

As a reference condition, ND was modeled as three-dimensional Brownian motion:

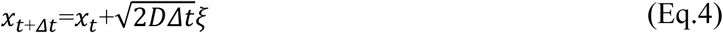

Where *ξ*is a 3-component vector with each component drawn independently from a standard normal distribution (mean 0, unit variance). No state transitions occur in this regime. ND trajectories serve as controls for evaluating classification and transition-detection performance (50).

Our first process, fold↔unfold, was modeled as a reversible two-state continuous-time Markov chain(9, 51) (Figure 1a). We use the labels ‘fold’ and ‘unfold’ here, but they can refer to any pair of conformations with distinguishable diffusion coefficients:

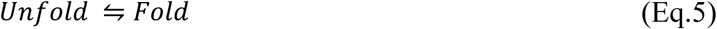

with rate constants sampled from log-uniform priors (1–25 s⁻¹). Although log-uniform sampling balances the log-rate distribution, the stationary switching intensity λ (Eq.3) is non-linear in the two rates and concentrates the training set in intermediate-λ regimes. To prevent this imbalance, the sampled pairs were optionally stratified into slow, medium, and fast λ-bins, ensuring equal representation of each switching regime during training.

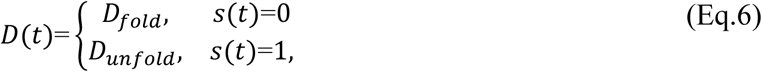

The ‘folded’ state *s*=0 was modeled as a conformationally compact state with higher translational mobility than the ‘unfolded’ state *s*=1, consistent with reduced hydrodynamic radius arising from increased intramolecular contacts and chain compaction relative to the unfolded chain. A dimensionless ratio of diffusion coefficients, *f*=D_fold_/D_unfold_:

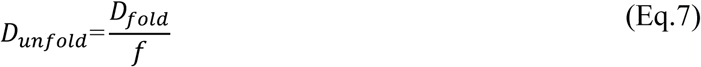

For training, we chose a range of diffusion coefficients that overlap the experimental conditions we observe in the current work. The folded state is therefore distinguished only by its elevated diffusion coefficient, representing conformational restriction without spatial tethering. Ratios *f* closer to 1 represent a more difficult problem for the algorithm because the two states are less distinct by translational diffusion. This contrast corresponds to the fixed diffusivity values used in the noise-augmented simulations (*D*_0_=8.0 μm² s⁻¹, *D*_1_=2.0μm² s⁻¹; *f*=4 ×).

Our second process, ND↔CD, was modeled as a two-state kinetic process(10, 52) (Figure 1b):

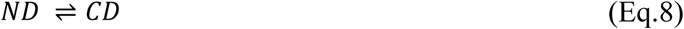

with transition rates *k*_ads_ and *k*_des_ sampled from log-uniform priors (1–30 s⁻¹) subject to the observability constraint in Eq.2. State transitions were implemented using exact exponential discretization of the continuous-time Markov process:(53, 54)

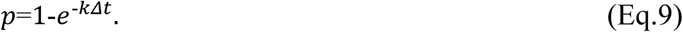

In the ND state, particles underwent Brownian motion with coefficient D_ND_ Upon transition to CD, motion switched to an Ornstein–Uhlenbeck (OU) process (object tethered to a thermal spring) centered at the binding location *x*_0_:(55)

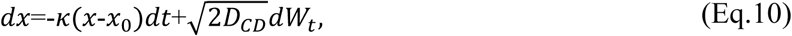

The confinement stiffness was defined as *κ*=1/*τ*_conf_, where *τ*_conf_ was sampled between 5 and 80 frames. This range is the confinement analog of the Eq. 2 observability constraint. The lower bound lets the OU process relax into its confined distribution within a CD dwell; the upper bound keeps CD distinguishable from slow ND. The confinement scale *σ*was sampled between 0.03 and 0.25 μm, and the CD diffusivity was set to

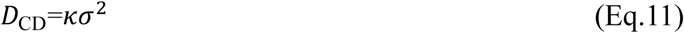

which yields a stationary positional variance consistent with the specified confinement scale. Minimum dwell-time constraints were applied to avoid spurious short-lived CD events. Together, these choices produce realistic ND↔CD trajectories. In these, CD dwells exhibit both a reduced diffusion coefficient and spatial confinement around the binding center *x*_0_, while ND dwells reproduce free Brownian motion.

### Spatiotemporal Representation

Each valid trajectory window was transformed into complementary spatial–temporal representations designed to capture volumetric structure, planar anisotropy, and dynamic evolution of motion (Figure 1c).

### 3D Time-Binned Voxel and 2D Time-Binned Kernel Density Estimation (KDE) Encoding

Trajectory coordinates were centered and scaled to a normalized cubic domain before being discretized into a 16 × 16 × 16 spatial grid. The 512-frame window was subdivided into 32 equal temporal bins, and within each bin, particle positions were accumulated into a 3D occupancy histogram. This resulted in a normalized tensor of size 32 × 16 × 16 × 16, encoding the time-resolved spatial distribution of the particle and capturing confinement geometry and changes in spatial exploration over time(48).

Planar projections were computed in the XY, XZ, and YZ planes for each temporal bin. 2D histograms were optionally smoothed using a Gaussian kernel to generate KDE maps of size 32 × 16 × 16. Although these projections are formally derivable from the 3D voxels (by summing along each axis), providing them explicitly to the network amounts to a pre-filtering step. The projections expose planar anisotropy and directional bias at much higher signal-to-noise than the corresponding voxel slices, making these features directly learnable rather than inferred from sparse input. All representations were normalized and stored together with frame-level state labels and extracted kinetic parameters for downstream analysis.

The same representation pipeline was applied identically to both the clean and noise-augmented datasets. The clean simulation used a stride of 32 frames, producing multiple overlapping windows per trajectory. All windows from a given trajectory remain within a single partition, but the effective number of independent trajectories governs generalization. The clean-tier results are therefore interpreted as an upper-bound reference rather than a primary performance claim. Detailed analysis of the clean-trained model - including dwell-time survival distributions, rate recovery accuracy, and temporal resolution limits for both cases- is provided in *Supporting Information Section S3 and Figure S1*.

### Noise-Aware Two-State Diffusion Simulations

#### Synthetic dataset generation with experimental noise

We simulated two-state trajectories using a continuous-time Markov switching process coupled to state-dependent 3D Brownian motion. Each trajectory alternates between two states with fixed diffusivities *D*_0_=8.0*μm*^2^/*s*^-1^ and *D*_1_=2*μm*^2^/*s*^-1^ or *D*_1_=0.5*μm*^2^/*s*^-1^(ND↔CD), sampled at a fixed frame interval *Δt*=5×10^-4^s. To span slow through fast exchange relative to the network time bin, we sampled the total exchange rate *k_Σ_*=*k*_01_+*k*_10_uniformly in *log*_10_(*k_Σ_ dt_bin_*)over [-3.0,1.2], where *dt_bin_*is the temporal-bin duration used by the model. We enforced symmetric switching (*k*_01_=*k*_10_=*k_Σ_* /2)to maintain equal steady-state occupancy. A total of 4,000 trajectories were simulated per case, with lengths sampled uniformly between 1024 and 2048 frames.

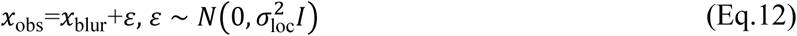

Trajectories were propagated by sub-stepped ND dynamics using *N*_sub_=20 sub-steps per frame, sufficient to converge within-frame displacement statistics to the continuous-time limit while remaining computationally tractable. Finite exposure was modeled as motion blur by averaging simulated positions over a fraction *f_blur_* of each frame, with *f_blur_* sampled uniformly from 0.6–1.0. This range reflects typical camera exposure fractions in single-molecule SPT experiments, where exposures shorter than 60% of the frame interval are rarely used due to signal-to-noise constraints. After blur, isotropic Gaussian localization noise was added independently to each coordinate with standard deviation *σ_loc_*, sampled log-uniformly from 1–50 nm (28, 56).

Trajectories were segmented into 512-frame windows (stride 512) and converted into time-resolved tensors computed over 32 temporal bins: (i) 3D voxel occupancy volumes and (ii) 2D projected density maps. This contrasts with the clean simulation pipeline, which used a stride of 32 frames to produce multiple overlapping windows per trajectory. The dataset was partitioned 80:10:10 into training, validation, and test sets at the trajectory level, meaning that all 512-frame windows derived from a given trajectory were assigned to the same split. This prevents leakage of temporally correlated windows between training and evaluation, which would otherwise inflate apparent performance. Under this partitioning, the test set contains ∼400 trajectories spanning independently sampled exchange rates. Each trajectory contributes 2–4 windows evaluated with independent noise realizations (independently sampled *σ_loc_* and *f_blur_*), providing robust coverage of the 18 exchange-rate bins sampled uniformly over *log*_10_(*k_Σ_ dt_bin_*) ∈ [-3.0,+1.2]. Ground-truth state sequences, transition events, and kinetic parameters were retained for supervision and evaluation but were not used as inputs. Complete windowing parameters and the maximum-likelihood rate-extraction equations used to generate these ground-truth kinetic labels are given in *Supporting Information Section S1*. Effective diffusion coefficients were estimated from frame-to-frame displacements as the squared step length divided by 6*Δt*. A noise-corrected estimate was also computed by subtracting the expected localization-noise contribution 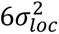 from the mean squared step length before dividing by 6*Δt* (57). The noise-aware training set spanned clean to heavy noise within a single distribution: 20% of trajectories were simulated noise-free (*σ_loc_* = 0, no motion blur), while the remaining 80% drew localization precision and motion-blur fraction from experimentally plausible ranges. Noise parameter ranges are summarized in *Supporting Information Table S1*.

### DeepFusion3D architecture and training with noise

Each noise-aware trajectory window is encoded as time-binned 3D voxel and 2D KDE tensors, processed by parallel Conv3D/Conv2D encoders,(58, 59) and fused via a shared multilayer perceptron (MLP)(60) to produce bin-wise state and transition predictions. The clean-trained model takes these same multimodal inputs and uses this same convolutional backbone but operates as a per-bin spatial classifier without temporal context. It has no Gated Recurrent Unit (GRU),(61, 62) no kinetic feature branch, and no *dt_bin_* conditioning, isolating what the spatial representations alone can recover from ideal data. Data were split at the trajectory level (80:10:10); full details are in *Supporting Information Section S2a*.

In the noise-aware model, the temporal-bin axis T is preserved through the encoders and integrated with a *dt*_bin_-conditioned bidirectional GRU, improving temporal reasoning in fast-switching regimes where blur and localization scatter reduce per-bin separability. We chose a GRU over an LSTM because the two perform comparably on the short 32-bin sequences used here. The GRU has fewer parameters (two gates rather than three) and trains faster, an advantage given the breadth of kinetic and noise conditions sampled during training. The bidirectional recurrence aggregates evidence across neighboring temporal bins, recovering transitions whose signatures are smeared across multiple bins by blur and localization noise. To retain rate information that spatial occupancy can lose under strong blur, we also compute per-bin kinetic features from the measured coordinates and fuse them through a gated MLP branch when raw *xyz* is available.

Training minimizes a weighted multi-task objective combining frame-level state classification, transition detection, state–transition consistency, and exchange-scale regression losses, with label smoothing and total-variation regularization applied for noise stability. Each criterion contributes a complementary supervision signal. Frame-level state classification provides a dense per-bin label that stabilizes gradients across the full window. Transition detection localizes the sparse switching events that the dense per-bin loss alone tends to smooth over. The state–transition consistency term couples the two, so that predicted transitions align with predicted state boundaries. The exchange-scale regression directly anchors the recovered kinetic rate. Combining these objectives proved more robust than training on transition detection alone, particularly in noisy and fast-switching regimes where individual criteria are each weakly identified. Full training configuration and hyperparameters for both the noise-aware and clean-trained models are provided in *Supporting Information Section S2b*.

### Noise-Augmented Transition Detection and Kinetic Recovery from DeepFusion3D

Figure 2 compares clean-trained and noise-aware models for transition detection and dwell-time kinetics in the fold↔unfold and ND↔CD systems. Both models are evaluated on identical noise-corrupted input.

**Figure 2.**
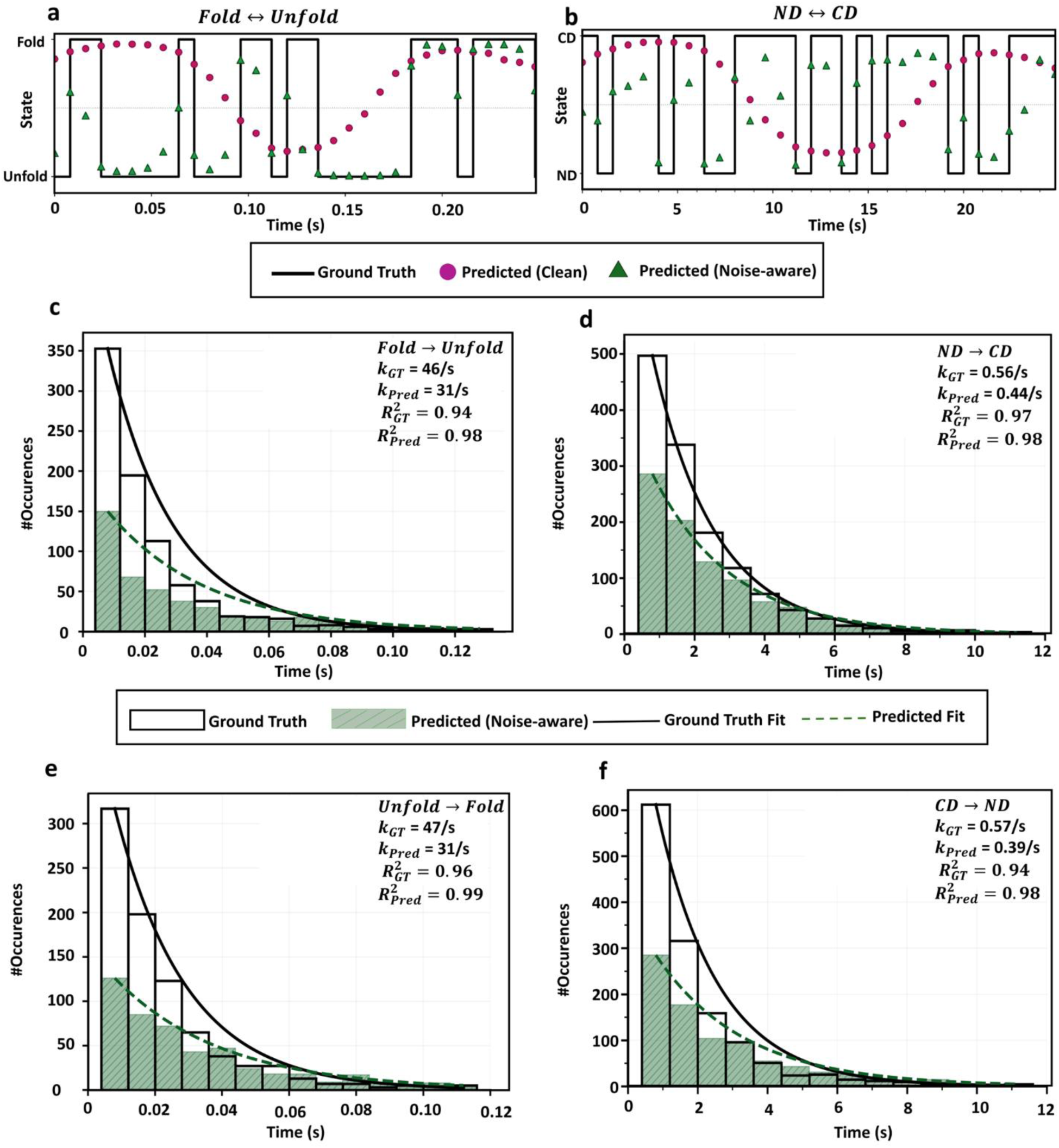
Noise-aware training recovers transition detection and dwell-time kinetics. (a) A representative trajectory from the *fold↔unfold* system, evaluated by both models on identical input. Ground truth (black step trace), clean-trained model predictions (pink circles), and noise-aware model predictions (green triangles) are overlaid. The clean-trained model exhibits dwell-spanning errors across multiple consecutive bins, while the noise-aware model closely tracks the ground truth with mismatches confined to transition boundaries. (b) A representative trajectory from the ND↔CD adsorption–desorption system, evaluated by both models on identical input. Same styling as (a). The clean-trained model shows extended dwell-level mislabeling; the noise-aware model accurately places transitions throughout. (c) Dwell-time analysis for the Fold→Unfold direction from the noise-aware model. Histogram bars show dwell-length counts (open: ground truth; hatched: predicted) with single-exponential fits (solid black: ground truth; dashed green: predicted). Recovered rates: *k*_GT_ = 46 s⁻¹, *k_pred_* = 31 s⁻¹, 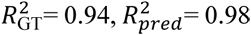. (d) Dwell-time analysis for the ND→CD direction from the noise-aware model. Same styling as (c). Recovered rates: *k*_GT_ = 0.56 s⁻¹, *k_pred_* = 0.44 s⁻¹, 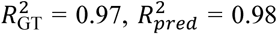. (e) Dwell-time analysis for the Unfold→Fold direction. Same styling as (c). Recovered rates: *k*_GT_ = 47 s⁻¹, *k_pred_* = 31 s⁻¹, 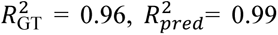. (f) Dwell-time analysis for the CD→ND direction. Same styling as (c). Recovered rates: *k*_GT_ = 0.57 s⁻¹, *k_pred_*= 0.39 s⁻¹, 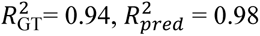.

In the fold↔unfold case (Figure 2a), the clean-trained model, applied to the noisy input, shows extended mislabeling within dwells, with errors spanning multiple bins. In contrast, the noise-aware model, applied to the same input, confines mismatches to transition boundaries, while states are correctly assigned elsewhere in the trajectory. This boundary localization reflects the physics of two-state switching. Near a transition, the trajectory’s displacement statistics evolve continuously as the system spends increasing fractions of consecutive bins in the new state (63). No classifier operating on finite windows can perfectly resolve an instantaneous switch. Boundary errors are therefore the irreducible minimum consistent with the sampling rate and bin width. The dwell-interior errors produced by the clean-trained model, by contrast, indicate that the model has learned noise-free displacement features that do not transfer to measurement-realistic conditions. The errors arise not from physical ambiguity but from distributional mismatch between training and test data. Boundary errors compress inferred dwell-time distributions predictably: short dwells are preferentially lost, a bias directly quantified in the survival analysis below (Figure 2c–f). Dwell-interior errors, by contrast, introduce unpredictable bias at arbitrary positions within states and cannot be corrected post hoc. The same trend appears in the ND↔CD case (Figure 2b): noise-aware training yields boundary-localized errors and accurate transition placement despite motion blur and localization scatter.

Dwell-time survival analysis (Figure 2c–f) shows that DeepFusion3D recovers the switching kinetics across all transitions. It captures the exponential dwell-time statistics and near-symmetric forward and reverse rates within a consistent offset from ground truth. For the fold↔unfold case (Figure 2c,e), single-exponential fits faithfully reproduce the dwell-time decay, with the recovered rate offset by a fixed factor: Fold→Unfold (*k*_GT_ = 46 s⁻¹, *k_pred_* = 31 *s*⁻¹, 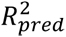 = 0.98) and Unfold→Fold (*k*_GT_= 47 *s*⁻¹, *k_pred_*= 31 s⁻¹, 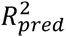 = 0.99). For the ND↔CD case (Figure 2d,f), the same consistent offset is observed, with comparably high fit quality: ND→CD (*k*_GT_= 0.56 s⁻¹, *k_pred_*= 0.44 *s*⁻¹, 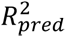 = 0.98) and CD→ND (*k*_GT_= 0.57 s⁻¹, *k_pred_* = 0.39 *s*⁻¹, 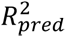 = 0.98). Across all four transitions, 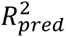 > 0.97. The offset is smallest for ND↔CD (∼21–32%) and somewhat larger for fold↔unfold (∼33–34%), scaling predictably with the diffusivity contrast between states. This reflects the smaller diffusivity contrast in fold↔unfold (4× versus 16× in ND↔CD): when the contrast is small, short dwells straddling a bin boundary are harder to distinguish from the surrounding state and are absorbed into it, biasing inferred rates downward. Higher contrast makes even brief excursions produce displacement signatures distinct enough to be resolved. The corresponding analysis for the clean-trained model is provided in *Supporting Information (Figure S1)*.

The offset is one-sided,*k_pred_* < *k* for all four transitions, and follows directly from finite bin width. Dwells shorter than *Δt* are absorbed into adjacent bins rather than resolved, so the histogram is depleted at short *τ* and ⟨*τ*⟩ is inflated; the fitted rate *k_pred_* = 1/⟨*τ*⟩ is correspondingly biased downward. Because this depletion scales with *τ* itself, the histogram remains approximately exponential, which is why single-rate fits succeed (*R*² > 0.93) even as the recovered rate sits slightly below ground truth. The effect is essentially unchanged between clean and noisy training, indicating that motion blur and localization scatter contribute no systematic bias beyond this intrinsic discretization limit.

### DeepFusion3D Reproduces the Kinetics–Diffusion Relationship with Measurement Noise

Rapid switching collapses the bimodal *D_eff_* distribution toward an occupancy-weighted mean diffusion coefficient. Figure 3 tests whether DeepFusion3D has learned this physical relationship rather than memorizing state-specific displacement signatures. Here the simulations are run at the diffusivities of the two experimental systems analyzed below (Figure 5; RNA fold↔unfold: D₀ = 0.45, D₁ = 0.20 µm² s⁻¹; polymer brush ND↔CD: D₀ = 21.5, D₁ = 11.3 µm² s⁻¹), both noise-free and with the training noise distribution applied. We ask whether its predictions reproduce the distribution of diffusion coefficients as the kinetics speed up under realistic measurement noise - from slow exchange, where low- and high-*D* states are distinguishable, to fast exchange, where they average to a single *D*. In both fold↔unfold and ND↔CD systems, predicted and ground-truth densities remain co-localized across the full kinetic range, showing that the model tracks rate-dependent changes in *D_eff_* despite motion blur and localization scatter. In the slow-exchange regime *log*_10_((*k*_01_+*k*_10_)*dt_bin_* ≪ 0, most bins contain no transitions, so *D_eff_* clusters near state-specific values, forming two horizontal bands. These correspond to two conformational states in fold↔unfold (Figure 3a, b) and to normally diffusing vs. confined particles in ND↔CD (Figure 3c, d). The model reproduces these bands in the noise-free simulations (Figure 3a, c); with noise applied (Figure 3b, d), the bands broaden and partially fill the region between them as the localization error approaches the *D*₀ − *D*₁ gap, although both bands remain discernible at slow exchange. At intermediate exchange *log*_10_((*k*_01_+*k*_10_)*dt_bin_* ≈ 0, within-bin mixing becomes common and *D_eff_* spans a continuum connecting the two states’ values of D. The model captures this bridge region, which is a key regime because ambiguity arises from kinetic mixing rather than measurement noise alone.

**Figure 3.**
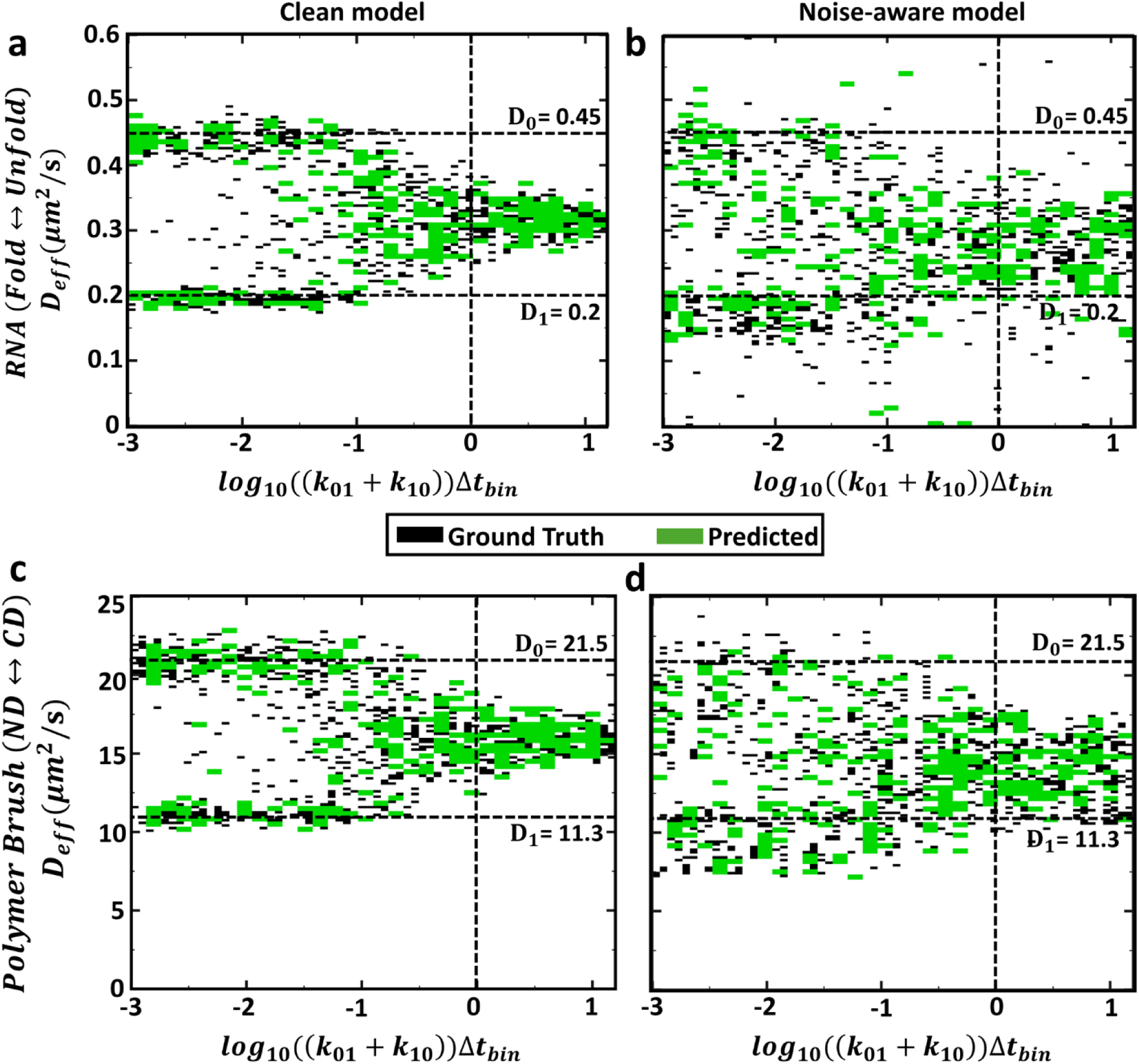
DeepFusion3D recovers the joint kinetic–diffusive distribution at the Figure 5 experimental D values. Joint density of *D_eff_* vs. *log*₁₀((*k*₀₁ + *k*₁₀) · *Δt_bin_*) on simulations run at the Figure 5 experimental diffusivities. (a) RNA fold↔unfold (*D*₀ = 0.45, *D*₁ = 0.20 µm² s⁻¹), matched-condition simulation with noise disabled. (b) RNA fold↔unfold, matched-condition simulation with the training noise distribution applied. (c) Polymer brush ND↔CD (*D*₀ = 21.5, *D*₁ = 11.3 µm² s⁻¹), matched-condition simulation with noise disabled. (d) Polymer brush ND↔CD, matched-condition simulation with the training noise distribution applied. Black = ground truth; green = DeepFusion3D prediction. Horizontal dashed lines mark *D*₀ and *D*₁; vertical dashed line separates slow- (left) from fast-exchange (right) regimes. With noise applied (b, d), the two lobes broaden and partially merge when *σ_loc_* approaches the *D*₀ − *D*₁ gap, consistent with DeepFusion3D’s saturation at low diffusivity contrast and the short analysis windows (0.256 s) used in the simulated benchmark.

In the fast-exchange limit *log*_10_((*k*_01_+*k*_10_)*dt_bin_* ≫ 0, rapid interconversion produces dynamic averaging and a narrowing of the *D_eff_* distribution toward an occupancy-weighted mean. This collapse arises from temporal discretization alone (Figure S2), and the model captures it under measurement noise (Figure S3); see Sections S5 and S6 for further discussion.

Overall, Figure 3 shows that DeepFusion3D tracks the ground-truth joint distribution at the experimental diffusivities, and that measurement noise broadens the distributions and, at these low contrasts, partially merges the two lobes, defining the regime in which per-state separation saturates; this delineates the conditions under which DeepFusion3D can be applied to experimental trajectories where blur and localization uncertainty are unavoidable.

Figure S4 reproduces this joint kinetic–diffusive analysis at the training diffusivities under realistic measurement noise (*D*₀ = 8.0, *D*₁ = 2.0 µm² s⁻¹ for fold↔unfold; *D*₀ = 8.0, *D*₁ = 0.5 µm² s⁻¹ for ND↔CD). At these larger diffusivity contrasts the slow-exchange bands remain resolved despite motion blur and localization scatter and predicted and ground-truth densities stay co-localized across the full switching range, including the fast-exchange regime where within-bin averaging narrows *D_eff_* toward an occupancy-weighted mean.

### Performance Analysis of DeepFusion3D

Figure 4 evaluates classification performance under clean and noisy conditions. This quantifies the benefit of noise-aware training and confirms that the model maintains balanced accuracy across both switching cases. Figure 4a shows that noise-aware training yields large, consistent accuracy gains over the clean-trained model. For fold↔unfold, accuracy increases from 68% to 90%; for ND↔CD, from 74% to 91%. The clean-trained model’s lower performance reflects the mismatch between its training distribution (clean trajectories) and the measurement-realistic test conditions. The noise-aware model, trained with motion blur and localization uncertainty explicitly incorporated, learns features that remain discriminative under these conditions and generalizes accordingly. Because the noise-aware model is trained across a range of conditions spanning clean to measurement-realistic noise, clean trajectories lie within its training distribution rather than outside it. The gains over the clean-trained model therefore reflect the breadth of this training distribution. Exposing the model to the full clean-to-noisy range, rather than to clean conditions alone, is what makes its learned features robust under measurement-realistic conditions. We hypothesize that this occurs because the GRU and *dt_bin_* conditioning force the model to learn temporal structure. This is evolution of displacement statistics across bins, rather than instantaneous displacement signatures. The confusion matrix symmetry in Figures 4b–c supports this interpretation: a model exploiting temporal structure has no reason to favor one state over the other, and the misclassification rates remain modest in both directions (8–13%), with no large systematic asymmetry between states.

**Figure 4.**
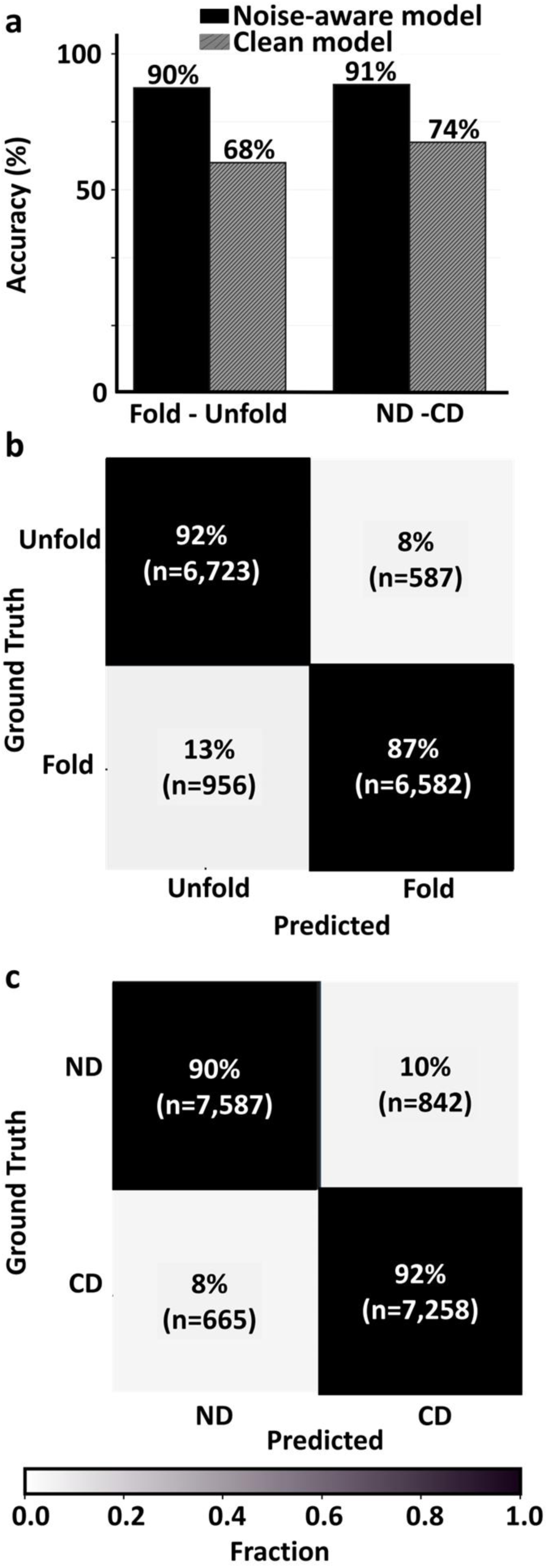
The noise-aware model achieves substantially higher per-bin classification accuracy despite operating under realistic measurement noise. **(a)** Per-bin state accuracy for the fold↔unfold system and the ND↔CD system, comparing the noise-aware model (solid black bars) and the clean-trained model (hatched grey bars) evaluated on their respective test sets. The noise-aware model reaches 90% for fold↔unfold and 91% for ND↔CD, versus 68% and 74% for the clean-trained counterparts. **(b)** Confusion matrix for the noise-aware model on the CASE2 (Unfold↔Fold) task. Unfold→Unfold: 6,723 (92%); Unfold→Fold: 587 (8%); Fold→Unfold: 956 (13%); Fold→Fold: 6,582 (87%). **(c)** Confusion matrix for the noise-aware model on the CASE1 (ND↔CD) task. ND→ND: 7,587 (90%); ND→CD: 842 (10%); CD→ND: 665 (8%); CD→CD: 7,258 (92%).

To confirm that performance gains reflect architectural design rather than training data, we trained the baseline architecture underlying the clean-trained model — which lacks the GRU temporal backbone, kinetic feature branch, and bin-duration conditioning added in DeepFusion3D — directly on noise-augmented data. Despite identical training conditions, this control achieves 49%/48% accuracy for fold↔unfold / ND↔CD, at the 50% chance level for binary classification. This demonstrates that the GRU temporal backbone, kinetic feature branch, and *dt_bin_* conditioning are necessary, not merely beneficial, for extracting kinetic information from noise-corrupted trajectories. Conversely, the noise-aware GRU model also identifies clean (noise-free) trajectories without retraining, achieving 61% (fold↔unfold) and 75% (ND↔CD) accuracy, both substantially above the 50% chance level. This confirms that the learned temporal features carry over to the clean regime; accuracy is below noise-matched performance (90%/91%) because the GRU and *dt_bin_* features are calibrated to the training noise envelope, but the model does not collapse to chance on clean inputs.

Figures 4b–c show that the noise-aware model’s accuracy is balanced across states, with no systematic bias toward either class. For fold↔unfold (Figure 4b), Unfold is correctly classified at 92% and Fold at 87%, with off-diagonal error rates of 8% and 13%. For ND↔CD (Figure 4c), ND is correctly classified at 90% and CD at 92%, with misclassification rates of 8–10% in both directions. These modest residual errors are consistent with bin-edge boundary effects rather than a large systematic class bias. Together, Figure 4 confirms that DeepFusion3D maintains high, balanced classification performance under realistic measurement conditions for both fold**↔**unfold and ND↔CD, supporting its application to experimental trajectories. We further characterized the noise-aware model on the all-noise dataset, quantifying its per-bin classification accuracy as a function of increasing noise measurement (Figure S5). The model sustains ∼91–94% accuracy through *σ_loc_* ≈ 25 nm (blur fraction 0.60) for both transition directions, declines to ∼60% (Folded → Unfolded) and ∼75% (CD → ND) at 40 nm, and approaches chance (∼52–56%) only at 50 nm.

Established methods such as vbSPT, vbSPTu, NOBIAS, and Spot-On (32, 33, 35, 36) extract per-state diffusion coefficients and transition rates in 2D trajectories with low noise and well-separated diffusive states. DeepFusion3D builds on this foundation, targeting a distinct combination of 3D input, realistic MINFLUX/multi-focal noise, low diffusivity contrast, and trajectory-resolved kinetics. To test whether DeepFusion3D’s per-state recoveries in the measurement regimes of the experimental RNA and polymer-brush systems analyzed below are consistent with a standard noise-aware classical method, we ran DeepFusion3D and vbSPTu on identical simulated trajectories matched to experimentally relevant D values (to be discussed next in Figure 5).

**Figure 5.**
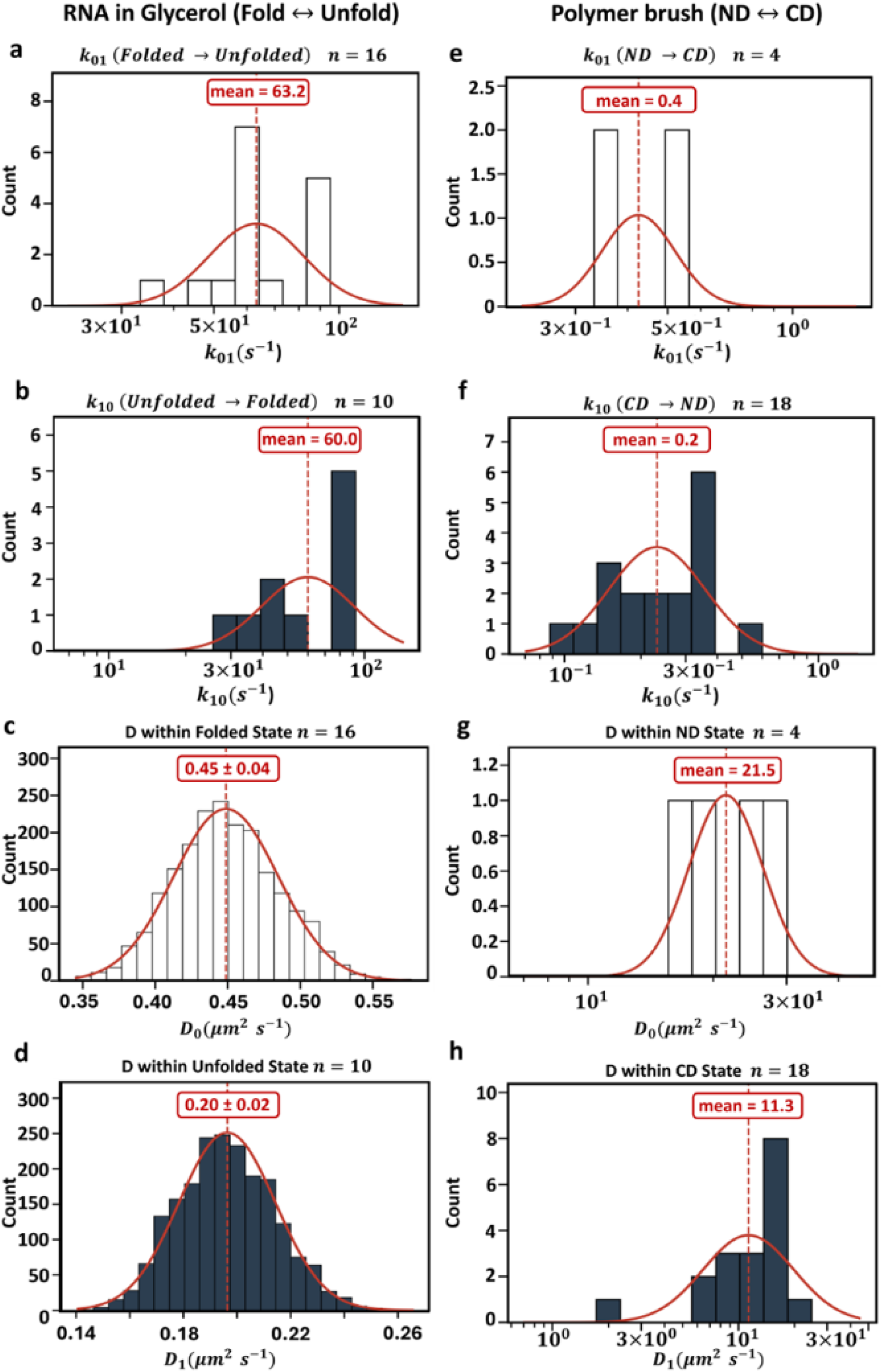
Per-state kinetics and diffusion for two experimental systems. DeepFusion3D decomposition of single-particle trajectories into two states, showing per-trajectory switching rates (*k*) and within-state diffusion coefficients (*D*). (a–d) RNA hairpin in glycerol (Fold ↔ Unfold); (e–h) polymer brush (ND ↔ CD). (a) Unfolding rate *k*_01_ (Folded → Unfolded), mean = 63.2 s⁻¹ (n = 16). (b) Folding rate *k*_10_ (Unfolded → Folded), mean = 60.0 s⁻¹ (n = 10). (c) Diffusion coefficient within the Folded state, *D*_0_ = 0.45 ± 0.04 μm² s⁻¹ (n = 16). (d) Diffusion coefficient within the Unfolded state, *D*_1_ = 0.20 ± 0.02 μm² s⁻¹ (n = 10). (e) Adsorption rate *k*_01_ (ND → CD), mean = 0.43 s⁻¹ (n = 4). (f) Desorption rate *k*_10_ (CD → ND), mean = 0.25 s⁻¹ (n = 18). (g) Diffusion coefficient in the ND (mobile) state, *D*_0_ = 21.5 μm² s⁻¹ (n = 4). (h) Diffusion coefficient in the CD (adsorbed) state, *D*_1_ = 11.3 μm² s⁻¹ (n = 18). In all panels, red curves are Gaussian fits and dashed lines mark the distribution means. Rate distributions (a, b, e, f) are per-trajectory dwell-time estimates. For the RNA hairpin, single-frame displacements at the experimental sampling interval (*Δt* = 0.178 ms) are comparable to the MINFLUX localization precision (*σ_loc_* ≈ 20 nm), so diffusion coefficients were extracted noise-aware, from the slope of mean-squared displacement versus lag time over *t* ≥ 0.89 ms; panels (c, d) show the bootstrap distributions of the resulting pooled *D*, with the quoted uncertainties given by the bootstrap standard deviations. For the polymer brush, sampled at a constant camera interval with displacements well above the localization floor, panels (g, h) show the per-trajectory within-state *D* distributions.

As shown in Figure S8, the two methods converge on essentially the same recovered D pair (DeepFusion3D 0.40 / 0.25 µm² s⁻¹, vbSPTu 0.374 / 0.231 µm² s⁻¹), with vbSPTu’s independent *σ_loc_*estimate matching the simulated 20 nm; this signal-to-noise regime is close to the resolution limit of any noise-aware HMM. With the polymer brush data, DeepFusion3D is more accurate on the absolute *D_ND_*, vbSPTu on the slow-state *D*. In both regimes the two approaches extract comparable usable state separation from noise-limited single-particle data, so DeepFusion3D’s per-state recoveries in these experimentally matched regimes are consistent with what a well-established classical method returns under matched conditions (*Supporting Information, Figure S8*). DeepFusion3D’s contribution over these classical methods is the 3D voxel + KDE multimodal input, a generalist noise-aware training distribution, and the ability to run inference on new trajectories without per-dataset HMM refitting.

### DeepFusion3D Resolves Per-State Kinetics and Diffusion Across Distinct Experimental Regimes

Having established that DeepFusion3D reliably recovers switching kinetics with realistic noise conditions for both fold↔unfold and ND↔CD systems, we next apply it to experimental SPT data as a proof-of-concept demonstration of its utility in real molecular systems. As a model of conformational transitions of the ‘folded-unfolded’ type, RNA trajectories in 98% glycerol at 22 °C were collected using MINFLUX nanoscopy(13, 14) on LD655-labeled human U1 snRNA Stem-Loop 2 RNA (64) (SL2-LD655; *Figure S6*). Glycerol was used as the solvent to slow diffusion to within the MINFLUX time resolution window. The dye-labeled RNA undergoes a temperature-dependent conformational transition that likely involves both dye-RNA and RNA-RNA stacking changes, and which lies below the complete unfolding temperature of the RNA. Representative RNA trajectories are shown in *Figure S7*. Full experimental details are provided in *Supporting Information Section S7*. For the RNA MINFLUX dataset, DeepFusion3D inference was run with a 64-frame sliding window (stride 64, 4 temporal bins per window at Δt = 0.178 ms giving dt_bin ≈ 2.85 ms) rather than the training-regime 512-frame window, in order to accommodate the significantly shorter raw-trajectory lengths after filtering (Section S7e). The dt_bin conditioning input is set accordingly at inference time; see Supporting Information Section S1 for the full windowing specification. Polymer brush trajectories were obtained from Fan et al. (2023)(65).

For the RNA hairpin, DeepFusion3D recovers essentially balanced folding–unfolding transitions with *k*_01_ = 63.2 s⁻¹ (Folded → Unfolded, n = 16 trajectories) and *k*_10_ = 60 s⁻¹ (Unfolded → Folded, n = 10 trajectories), giving 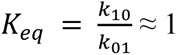. The hairpin therefore operates near its midpoint stability under these solution conditions (98% glycerol, 22 °C). The within-state diffusion coefficients cleanly separate the two conformations: pooled *D_Folded_* = 0.45 ± 0.04 μm² s⁻¹ (n = 16) versus pooled *D_Unfolded_* = 0.20 ± 0.02 μm² s⁻¹ (n = 10), a separation consistent with structural expectations. The recovered 2.25× ratio (*D_Folded_* = 0.45 vs *D_Unfolded_* = 0.20 µm² s⁻¹) sits below the noise-aware model’s fixed training contrast (f = 4 at *D*₀ = 8, *D*₁ = 2 µm² s⁻¹), consistent with the compressed *D* separation observed in the matched-condition benchmark where DeepFusion3D is operating slightly outside its trained diffusivity-contrast envelope (Figure S8). Because separation of trajectories into single-state segments is imperfect, residual weakly sub-diffusive behavior can bias the fitted diffusion coefficients; consistent with this, the fitted D decreases slightly as the fit interval is extended to longer lag times. The reported values therefore carry the stated uncertainties, estimated by trajectory bootstrap.

Because the diffusion coefficient depends only weakly on hydrodynamic size (*D* ∝ 1/*r* for a globular object under Stokes–Einstein), a 2.25× contrast would require the unfolded state to have a ∼2.25× larger hydrodynamic radius, more than expected for partially structured conformations; part of the contrast therefore likely reflects the segmentation and sub-diffusion bias noted above, in addition to changes in RNA compactness and dye packing. The model nonetheless resolves the underlying trend across the full distribution. Because panels c and d show bootstrap distributions of the pooled D, their widths reflect the precision of each estimate rather than molecule-to-molecule heterogeneity; the relative widths are comparable (∼9% and ∼10% of the mean). Full unfolding is not expected at 22 °C (SL2 Tm ≈ 60–70 °C), so the “Unfolded” state likely represents partially structured conformations that may include frayed stems, alternative base-pairing, or altered dye stacking rather than fully extended chains. Because MINFLUX probes motion in 98% glycerol (viscosity ∼1000× water), the absolute D values are approximately three orders of magnitude below aqueous-solution diffusion. The diffusivity contrast between the two states nonetheless provides a quantitative structural readout that the model recovers directly from the 2D MINFLUX trajectories without additional biochemical calibration. Because single-frame displacements at the experimental sampling interval (Δt = 0.178 ms) are comparable to the MINFLUX localization precision (σ_loc_ ≈ 20 nm), diffusion coefficients were estimated by binning *Δx* and *Δt* into super-steps and fitting D from the slope of mean-squared displacement versus lag time over the interval (t ≥ 0.89 *ms*) where the root-mean-squared displacement exceeds the localization-noise floor and the mean-squared displacement grows approximately linearly. The localization-noise magnitude estimated by the framework ( *σ_loc_*≈ 20 nm) determines the range of lag times over which the mean-squared displacement can be meaningfully analyzed, since diffusion coefficients are extracted only where the root-mean-squared displacement exceeds this floor. Trajectories whose displacements never significantly exceed the localization error over their duration yield no resolvable diffusive signal and were excluded from diffusion-coefficient estimation, although they still contribute to state classification and rate analysis. We note that MINFLUX can achieve substantially better localization precision than the *σ_loc_* ≈ 20 nm realized here - few-nanometer precision is routinely reached for slowly diffusing or immobile emitters, where longer photon-collection windows are available. In the present high-speed measurement (*Δt* = 0.178 ms), however, the limited photon budget per localization means precision is deliberately traded for temporal resolution, which is the regime the noise-aware treatment above is designed to handle.

For the polymer-brush, DeepFusion3D recovers a moderately asymmetric kinetic regime with mean *k*_01_ = 0.43 s⁻¹ (ND → CD, adsorption, n = 4 trajectories) and mean *k*_10_ = 0.25 s⁻¹ (CD → ND, desorption, n = 18 trajectories). The 4.5× sample asymmetry between the two rate distributions (n = 18 vs n = 4) reflects a CD-dominant regime in which particles spend most of their time interacting with the brush and only a small subset of trajectories produce detectable ND excursions. The within-state diffusion coefficients show the expected physical separation: mean *D_ND_* = 21.5 μm² s⁻¹ (n = 4) for free unbound particles versus mean *D_CD_* = 11.3 μm² s⁻¹ (n = 18) for confined particles interacting with the brush polymer chains. This 1.9× contrast mirrors the confinement-induced mobility suppression established for this system.

To test if the ND↔CD dwell signature DeepFusion3D is trained against is preserved at the brush-relevant diffusivity contrast, we re-simulated the ND↔CD process — a brush-adjacent simulated setup at diffusivities approaching the Fan et al. (2023) measurement regime (D₀ = 32, D₁ = 14 µm² s⁻¹; above the training range of D₀ = 8, D₁ = 0.5 µm² s⁻¹) — and extracted the ground-truth dwell-time distributions. The GT dwells remain cleanly single-exponential in both directions (*k_GT_* = 48.5 s⁻¹ for ND → CD; 50.8 s⁻¹ for CD → ND; *R*² = 0.97 and 0.95; *Figure S9*). The simulated rates are set by the simulation prior and are not expected to match the ∼0.3 s⁻¹ scale observed in the Fan et al. data; the comparison validates GT recoverability under the brush-relevant diffusivity contrast, not the experimental brush timescale. On this noise-aware simulated set at D₀ = 32, D₁ = 14 µm² s⁻¹, DeepFusion3D collapses to a single-state assignment per window (k_Pred undefined), so Figure S9 shows only the ground truth. This saturation is specific to per-window state classification at this out-of-range diffusivity contrast; at the Figure 5 experimental D values, DeepFusion3D still recovers the per-state diffusivity separation in the matched-condition benchmark (Figure S8). The CD-state distribution is broader than the ND distribution and includes a low-D trajectory near 2 µm² s⁻¹, consistent with confined particles experiencing varying degrees of interaction with the brush polymer chains; the ND distribution, drawn from only four trajectories, is less well sampled. Notably, both observed diffusivity populations sit above the training range (simulated *D_0_* = 8 and *D*_1_ = 0.5 μm² s⁻¹), so the brush states were assigned by relative diffusivity within the dataset, the higher-D population labeled ND and the lower-D population labeled CD, rather than by absolute D matching to training values.

Several caveats constrain interpretation. RNA trajectories were acquired with 2D MINFLUX, whereas DeepFusion3D was trained on 3D simulations; the planar KDE projections that dominate classification remain applicable to 2D data. Within-state D estimates require a minimum number of step displacements per state (pooled across trajectories for the RNA hairpin; per trajectory for the polymer brush), and the reported n counts reflect the trajectories contributing to each estimate. Both RNA and polymer brush per-state diffusivities sit outside the training ranges (*D*_0_ = 8, *D*_1_ = 2 μm² s⁻¹ for fold↔unfold; *D*₀ = 8, *D*₁ = 0.5 µm² s⁻¹ for ND↔CD); the method relies on within-system diffusivity contrast rather than absolute values, and the inferred contrasts are internally consistent. For the polymer brush, both populations sit above *D*_0_ = 8 μm² s⁻¹, so state labels were assigned by observed diffusivity (higher-D → ND, lower-D → CD) - a clustering-mode application on out-of-distribution data that the RNA analysis did not require. Rate estimates are subject to the standard SPT kinetics bias: trajectories that never switch contribute no direct rate estimate, biasing distributions toward the faster-switching subset. These limitations constrain absolute-timescale and brush-label interpretation but do not affect the per-state kinetic and diffusive heterogeneity observed in either system.

## Conclusions and Future Outlook

DeepFusion3D is a noise-aware, multimodal deep learning framework that extracts two-state switching kinetics from SPT using sliding windows It fuses time-binned 3D voxel occupancy with time-binned 2D KDE projections (XY/XZ/YZ) and uses a shared bidirectional GRU to learn fold↔unfold and normal-to-confined diffusion (ND↔CD) switching while regressing a continuous exchange-rate scale. Trained across a range of motion-blur and localization-noise conditions, DeepFusion3D achieves high, balanced performance on its in-distribution noisy test set (90% accuracy for fold↔unfold; 91% for ND↔CD) with low, symmetric misclassification (∼8–13%). A clean-trained model evaluated on its own noise-free test set reaches 68% and 74%. Training across the full clean-to-noisy range, rather than on clean trajectories alone, is what drives robust inference under measurement-realistic noise.

Applied to polymer brush and RNA in glycerol trajectories, DeepFusion3D resolves per-state transition rates and within-state diffusion coefficients across two mechanistically distinct regimes. In the RNA hairpin, it recovers a near-balanced folding–unfolding equilibrium (*K_eq_* ≈ 1) with a resolved diffusivity contrast between the Folded and Unfolded states, consistent with the small hydrodynamic change expected for partial conformational rearrangement rather than complete unfolding. In the polymer brush, it recovers a CD-dominant adsorption–desorption regime, with ND and CD states separated by a ∼1.9× diffusivity contrast and a strongly asymmetric dwell-time population favoring the confined state. Together these results span roughly two orders of magnitude in exchange rate and demonstrate recovery of the joint kinetic–diffusive structure of two-state systems.

Several open questions are raised by these results. The current model assumes a fixed sampling interval *Δt* during training and inference, whereas MINFLUX and other adaptive-sampling modalities produce highly irregular per-step *Δt* spanning multiple decades. A natural extension is to condition the recurrent backbone on per-step *Δt* directly, for example, by encoding *Δt* as an explicit input feature at each temporal bin, enabling the model to learn state assignments and kinetic scales natively from irregularly sampled trajectories rather than relying on downstream corrections. Beyond the per-state kinetics resolved here, could DeepFusion3D be extended to map continuous spatial kinetic landscapes in live-cell SPT, where the microenvironment varies on subcellular length scales? Would a three-state extension incorporating, for example, an intermediate partially folded state reveal kinetic heterogeneity that two-state classification obscures? And can the motional narrowing correction derived from the continuous exchange-scale output be used to recover true state-specific diffusivities in experimental trajectories where ground truth is unavailable? Together these directions define a natural roadmap for extending the DeepFusion3D framework from proof-of-concept to a broadly deployable tool for quantitative single-molecule biophysics (66).

## Supplementary Material

See the supplementary material for trajectory windowing and kinetic extraction (Sec. S1); the DeepFusion3D network architecture and training procedure (Sec. S2); clean-baseline dwell-time recovery and temporal resolution limits (Sec. S3, Fig. S1); censor-aware dwell-time analysis (Sec. S4); motional narrowing of the effective diffusion coefficient in noise-free simulations (Sec. S5, Fig. S2); ground-truth and predicted kinetic–diffusive distributions (Sec. S6, Figs. S3 and S4); per-bin classification accuracy as a function of measurement noise (Fig. S5); experimental details for the polymer brush and RNA-in-glycerol MINFLUX measurements, including trajectory filtering and per-state rate and diffusivity extraction (Sec. S7, Figs. S6 and S7); a comparison of DeepFusion3D with vbSPTu (Fig. S8); ND↔CD dwell-time distributions at a brush-adjacent diffusivity contrast (Fig. S9); and the noise-augmented simulation parameters (Table S1).

## Acknowledgments

C.F.L. thanks the Jerry A. Walker Chair for partial support of this project. The authors thank Prof. Stephan Link and Dr. Lawrence Tauzin for helpful discussions.

## Author Contributions

J.C., M.G., and C.F.L. designed the study. J.C. developed the model and software. J.C., S.C., and R.B. performed the simulations. S.A. performed the RNA experiments. J.C. and S.A. performed the data analysis. J.C. wrote the original draft. M.G. and C.F.L. supervised the work and acquired funding. All authors reviewed and edited the manuscript and approved the final version.

## Declaration of Interests

The authors declare no competing interests.

## Data Availability

The DeepFusion3D source code and the simulated and experimental datasets that support the findings of this study are available from the corresponding author upon reasonable request.

## Notes

### Competing Interest Statement

The authors have declared no competing interest.

## References

1. Shen, H., L.J. Tauzin, R. Baiyasi, W. Wang, N. Moringo, B. Shuang, and C.F. Landes. 2017. Single particle tracking: from theory to biophysical applications. Chem. Rev. 117:7331–7376, doi: 10.1021/acs.chemrev.6b00815.

2. Saxton, M.J., and K. Jacobson. 1997. Single-particle tracking: applications to membrane dynamics. Annu. Rev. Biophys. Biomol. Struct. 26:373–399, doi: 10.1146/annurev.biophys.26.1.373.

3. Guerra, L.F., T.W. Muir, and H. Yang. 2025. Temperature-dependent translation-rotation diffusivity divergence in hot Brownian motion directly observed by single-particle T-jump tracking. J. Phys. Chem. C 129:2083–2089, doi: 10.1021/acs.jpcc.4c07993.

4. Zhao, T., C.Y. Wang, J.W. Chu, and H. Yang. 2025. Tracking spatially heterogeneous dynamics of single nanoparticles near liquid-solid interfaces. J. Phys. Chem. B 129:4229–4240, doi: 10.1021/acs.jpcb.4c08792.

5. Zhang, M.L., H.Y. Ti, P.Y. Wang, and H. Li. 2021. Intracellular transport dynamics revealed by single-particle tracking. Biophys. Rep. 7:413–427, doi: 10.52601/bpr.2021.210035.

6. Karunatilaka, K.S., and D. Rueda. 2009. Single-molecule fluorescence studies of RNA: a decade’s progress. Chem. Phys. Lett. 476:1–10, doi: 10.1016/j.cplett.2009.06.001.

7. Pirchi, M., G. Ziv, I. Riven, S.S. Cohen, N. Zohar, Y. Barak, and G. Haran. 2011. Single-molecule fluorescence spectroscopy maps the folding landscape of a large protein. Nat. Commun. 2:493, doi: 10.1038/ncomms1504.

8. Zhuang, X., H. Kim, M.J.B. Pereira, H.P. Babcock, N.G. Walter, and S. Chu. 2002. Correlating structural dynamics and function in single ribozyme molecules. Science 296:1473–1476, doi: 10.1126/science.1069013.

9. Vestergaard, C.L., P.C. Blainey, and H. Flyvbjerg. 2018. Single-particle trajectories reveal two-state diffusion-kinetics of hOGG1 proteins on DNA. Nucleic Acids Res. 46:2446–2458, doi: 10.1093/nar/gky004.

10. Tauzin, L.J., B. Shuang, L. Kisley, A.P. Mansur, J. Chen, A. De Leon, R.C. Advincula, and C.F. Landes. 2014. Charge-dependent transport switching of single molecular ions in a weak polyelectrolyte multilayer. Langmuir 30:8391–8399, doi: 10.1021/la5012007.

11. Yan, Q., X. Li, J. Luo, and M. Zhao. 2025. Single-molecule fluorescence imaging of energy-related catalytic reactions. Chem. Biomed. Imaging 3:280–300, doi: 10.1021/cbmi.4c00112.

12. Xu, W., J.S. Kong, Y.-T.E. Yeh, and P. Chen. 2008. Single-molecule nanocatalysis reveals heterogeneous reaction pathways and catalytic dynamics. Nat. Mater. 7:992–996, doi: 10.1038/nmat2319.

13. Carsten, A., A.V. Failla, and M. Aepfelbacher. 2025. MINFLUX nanoscopy: visualising biological matter at the nanoscale level. J. Microsc. 298:219–231, doi: 10.1111/jmi.13306.

14. Eilers, Y., H. Ta, K.C. Gwosch, F. Balzarotti, and S.W. Hell. 2018. MINFLUX monitors rapid molecular jumps with superior spatiotemporal resolution. Proc. Natl. Acad. Sci. U. S. A. 115:6117–6122, doi: 10.1073/pnas.1801672115.

15. Vogler, B.T.L., G. De Angelis, Z. Zhao, C. Eggeling, and F. Reina. 2025. Parameter optimization for MINFLUX microscopy enabled single particle tracking. Commun. Biol. 8:1573, doi: 10.1038/s42003-025-09060-1.

16. Pavani, S.R.P., M.A. Thompson, J.S. Biteen, S.J. Lord, N. Liu, R.J. Twieg, R. Piestun, and W.E. Moerner. 2009. Three-dimensional, single-molecule fluorescence imaging beyond the diffraction limit by using a double-helix point spread function. Proc. Natl. Acad. Sci. U. S. A. 106:2995–2999, doi: 10.1073/pnas.0900245106.

17. von Diezmann, L., Y. Shechtman, and W.E. Moerner. 2017. Three-dimensional localization of single molecules for super-resolution imaging and single-particle tracking. Chem. Rev. 117:7244–7275, doi: 10.1021/acs.chemrev.6b00629.

18. Gustavsson, A.K., P.N. Petrov, M.Y. Lee, Y. Shechtman, and W.E. Moerner. 2018. 3D single-molecule super-resolution microscopy with a tilted light sheet. Nat. Commun. 9:1–8, doi: 10.1038/s41467-017-02563-4.

19. von Diezmann, L., M.Y. Lee, M.D. Lew, and W.E. Moerner. 2015. Correcting field-dependent aberrations with nanoscale accuracy in three-dimensional single-molecule localization microscopy. Optica 2:985–993, doi: 10.1364/optica.2.000985.

20. Michalet, X. 2010. Mean square displacement analysis of single-particle trajectories with localization error: Brownian motion in an isotropic medium. Phys. Rev. E – Stat. Nonlinear, Soft Matter Phys. 82:1–13, doi: 10.1103/PhysRevE.82.041914.

21. Heckert, A., L. Dahal, R. Tjian, and X. Darzacq. 2022. Recovering mixtures of fast-diffusing states from short single-particle trajectories. eLife 11:e70169, doi: 10.7554/eLife.70169.

22. Deschout, H., F.C. Zanacchi, M. Mlodzianoski, A. Diaspro, J. Bewersdorf, S.T. Hess, and K. Braeckmans. 2014. Precisely and accurately localizing single emitters in fluorescence microscopy. Nat. Methods 11:253–266, doi: 10.1038/nmeth.2843.

23. Wagner, T., A. Kroll, C.R. Haramagatti, H.G. Lipinski, and M. Wiemann. 2017. Classification and segmentation of nanoparticle diffusion trajectories in cellular micro environments. PLoS One 12:1–20, doi: 10.1371/journal.pone.0170165.

24. Muñoz-Gil, G., M.A. Garcia-March, C. Manzo, J.D. Martín-Guerrero, and M. Lewenstein. 2020. Single trajectory characterization via machine learning. New J. Phys. 22:013010, doi: 10.1088/1367-2630/ab6065.

25. Guigas, G., and M. Weiss. 2008. Sampling the cell with anomalous diffusion – the discovery of slowness. Biophys. J. 94:90–94, doi: 10.1529/biophysj.107.117044.

26. Muñoz-Gil, G., G. Volpe, M.A. Garcia-March, E. Aghion, A. Argun, C.B. Hong, T. Bland, S. Bo, J.A. Conejero, N. Firbas, et al. 2021. Objective comparison of methods to decode anomalous diffusion. Nat. Commun. 12:6253, doi: 10.1038/s41467-021-26320-w.

27. Thompson, R.E., D.R. Larson, and W.W. Webb. 2002. Precise nanometer localization analysis for individual fluorescent probes. Biophys. J. 82:2775–2783, doi: 10.1016/S0006-3495(02)75618-X.

28. Savin, T., and P.S. Doyle. 2005. Static and dynamic errors in particle tracking microrheology. Biophys. J. 88:623–638, doi: 10.1529/biophysj.104.042457.

29. Berglund, A.J. 2010. Statistics of camera-based single-particle tracking. Phys. Rev. E – Stat. Nonlinear, Soft Matter Phys. 82:011917, doi: 10.1103/PhysRevE.82.011917.

30. Krapf, D., N. Lukat, E. Marinari, R. Metzler, G. Oshanin, C. Selhuber-Unkel, A. Squarcini, L. Stadler, M. Weiss, and X. Xu. 2019. Spectral content of a single non-Brownian trajectory. Phys. Rev. X 9:011019, doi: 10.1103/PhysRevX.9.011019.

31. Seckler, H., and R. Metzler. 2022. Bayesian deep learning for error estimation in the analysis of anomalous diffusion. Nat. Commun. 13:6717, doi: 10.1038/s41467-022-34305-6.

32. Persson, F., M. Lindén, C. Unoson, and J. Elf. 2013. Extracting intracellular diffusive states and transition rates from single-molecule tracking data. Nat. Methods 10:265–269, doi: 10.1038/nmeth.2367.

33. Lindén, M., and J. Elf. 2018. Variational algorithms for analyzing noisy multistate diffusion trajectories. Biophys. J. 115:276–282, doi: 10.1016/j.bpj.2018.05.027.

34. Boles, A., R.J. Pyron, S. Shelby, and I. Sgouralis. 2026. Anchored Brownian motion and Bayesian methods for the analysis of single particle tracking data. J. Chem. Phys. 165:174108, doi: 10.1063/5.0341302.

35. Chen, Z., L. Geffroy, and J.S. Biteen. 2021. NOBIAS: analyzing anomalous diffusion in single-molecule tracks with nonparametric Bayesian inference. Front. Bioinforma. 1:742073, doi: 10.3389/fbinf.2021.742073.

36. Hansen, A.S., M. Woringer, J.B. Grimm, L.D. Lavis, R. Tjian, and X. Darzacq. 2018. Robust model-based analysis of single-particle tracking experiments with Spot-On. eLife 7:e33125, doi: 10.7554/eLife.33125.

37. Granik, N., L.E. Weiss, E. Nehme, M. Levin, M. Chein, E. Perlson, Y. Roichman, and Y. Shechtman. 2019. Single-particle diffusion characterization by deep learning. Biophys. J. 117:185–192, doi: 10.1016/j.bpj.2019.06.015.

38. Pineda, J., B. Midtvedt, H. Bachimanchi, S. Noé, D. Midtvedt, G. Volpe, and C. Manzo. 2023. Geometric deep learning reveals the spatiotemporal features of microscopic motion. Nat. Mach. Intell. 5:71–82, doi: 10.1038/s42256-022-00595-0.

39. Verdier, H., M. Duval, F. Laurent, A. Cassé, C.L. Vestergaard, and J.-B. Masson. 2021. Learning physical properties of anomalous random walks using graph neural networks. J. Phys. A Math. Theor. 54:234001, doi: 10.1088/1751-8121/abfa45.

40. Bo, S., F. Schmidt, R. Eichhorn, and G. Volpe. 2019. Measurement of anomalous diffusion using recurrent neural networks. Phys. Rev. E 100:010102, doi: 10.1103/PhysRevE.100.010102.

41. Xu, L.W.Q., S. Jazani, Z. Kilic, and S. Pressé. 2025. Single-molecule reaction-diffusion. Biophys. J. 124:1643–1657, doi: 10.1016/j.bpj.2025.04.008.

42. Chatterjee, J., S. Chatterjee, E. Gillett, N. Kovalenko, D. Fan, and C.F. Landes. 2026. Feature selection and hyperparameter optimization for machine learned classification of 3D single-particle tracking. Chem. Biomed. Imaging 4:79–91, doi: 10.1021/cbmi.5c00057.

43. Devlin, T., and K.G. Fleming. 2024. A team of chaperones play to win in the bacterial periplasm. Trends Biochem. Sci. 49:667–680, doi: 10.1016/j.tibs.2024.04.005.

44. Dutta, C., L.D.C. Bishop, J. Zepeda O, S. Chatterjee, C. Flatebo, and C.F. Landes. 2020. Imaging switchable protein interactions with an active porous polymer support. J. Phys. Chem. B 124:4412–4420, doi: 10.1021/acs.jpcb.0c01807.

45. Gu, J., Z. Wang, J. Kuen, L. Ma, A. Shahroudy, B. Shuai, T. Liu, X. Wang, G. Wang, J. Cai, and T. Chen. 2018. Recent advances in convolutional neural networks. Pattern Recognit. 77:354–377, doi: 10.1016/j.patcog.2017.10.013.

46. Xu, Y., X. Liu, X. Cao, C. Huang, E. Liu, S. Qian, X. Liu, Y. Wu, F. Dong, C.-W. Qiu, et al. 2021. Artificial intelligence: a powerful paradigm for scientific research. Innovation 2:100179, doi: 10.1016/j.xinn.2021.100179.

47. Volpe, G., C. Wählby, L. Tian, M. Hecht, A. Yakimovich, K. Monakhova, L. Waller, I.F. Sbalzarini, C.A. Metzler, M. Xie, et al. 2026. Roadmap on deep learning for microscopy. J. Phys. Photonics 8:012501, doi: 10.1088/2515-7647/ae0fd1.

48. Xiong, W., F. Huang, H. Zhang, and M. Jiang. 2024. 3D voxel reconstruction from single-view image based on cross-domain feature fusion. Expert Syst. Appl. 256:124957, doi: 10.1016/j.eswa.2024.124957.

49. Gisladottir, S., T. Loftsson, and E. Stefansson. 2009. Diffusion characteristics of vitreous humour and saline solution follow the Stokes Einstein equation. Graefe’s Arch. Clin. Exp. Ophthalmol. 247:1677–1684, doi: 10.1007/s00417-009-1141-3.

50. Burnecki, K., E. Kepten, Y. Garini, G. Sikora, and A. Weron. 2015. Estimating the anomalous diffusion exponent for single particle tracking data with measurement errors – an alternative approach. Sci. Rep. 5:11306, doi: 10.1038/srep11306.

51. Uversky, V.N. 2019. Intrinsically disordered proteins and their “Mysterious” (meta)physics. Front. Phys. 7:10, doi: 10.3389/fphy.2019.00010.

52. Moringo, N.A., L.D.C. Bishop, H. Shen, A. Misiura, N.C. Carrejo, R. Baiyasi, W. Wang, F. Ye, J.T. Robinson, and C.F. Landes. 2019. A mechanistic examination of salting out in protein–polymer membrane interactions. Proc. Natl. Acad. Sci. U. S. A. 116:22938–22945, doi: 10.1073/pnas.1909860116.

53. Ritort, F., C. Bustamante, and I. Tinoco. 2002. A two-state kinetic model for the unfolding of single molecules by mechanical force. Proc. Natl. Acad. Sci. U. S. A. 99:13544–13548, doi: 10.1073/pnas.172525099.

54. Kowalik, B., T. Schubert, H. Wada, M. Tanaka, R.R. Netz, and E. Schneck. 2015. Combination of MD simulations with two-state kinetic rate modeling elucidates the chain melting transition of phospholipid bilayers for different hydration levels. J. Phys. Chem. B 119:14157–14167, doi: 10.1021/acs.jpcb.5b05501.

55. Uhlenbeck, G.E., and L.S. Ornstein. 1930. On the theory of the Brownian motion. Phys. Rev. 36:823–841, doi: 10.1103/PhysRev.36.823.

56. Li, X., J. Dong, B. Li, Y. Zhang, Y. Zhang, A. Veeraraghavan, and X. Ji. 2020. Fast confocal microscopy imaging based on deep learning. In 2020 IEEE International Conference on Computational Photography (ICCP). pp. 1–12, doi: 10.1109/ICCP48838.2020.9105215.

57. Bullerjahn, J.T., and G. Hummer. 2021. Maximum likelihood estimates of diffusion coefficients from single-particle tracking experiments. J. Chem. Phys. 154:234105, doi: 10.1063/5.0038174.

58. Joudaki, M., M. Imani, and H.R. Arabnia. 2025. A new efficient hybrid technique for human action recognition using 2D Conv-RBM and LSTM with optimized frame selection. Technologies 13:53, doi: 10.3390/technologies13020053.

59. Liu, X., X. Li, L. Li, X. Su, and F. Chen. 2021. Dim and small target detection in multi-frame sequence using Bi-Conv-LSTM and 3D-Conv structure. IEEE Access 9:135845–135855, doi: 10.1109/ACCESS.2021.3110395.

60. Murtagh, F. 1991. Multilayer perceptrons for classification and regression. Neurocomputing 2:183–197, doi: 10.1016/0925-2312(91)90023-5.

61. Liu, X.D., B.H. Hou, Z.J. Xie, N. Feng, and X.P. Dong. 2024. Integrating gated recurrent unit in graph neural network to improve infectious disease prediction: an attempt. Front. Public Health 12:1397260, doi: 10.3389/fpubh.2024.1397260.

62. Huang, Z., F. Yang, F. Xu, X. Song, and K.L. Tsui. 2019. Convolutional gated recurrent unit-recurrent neural network for state-of-charge estimation of lithium-ion batteries. IEEE Access 7:93139–93149, doi: 10.1109/ACCESS.2019.2928037.

63. Watkins, L.P., and H. Yang. 2005. Detection of intensity change points in time-resolved single-molecule measurements. J. Phys. Chem. B 109:617–628, doi: 10.1021/jp0467548.

64. Hall, K.B. 1994. Interaction of RNA hairpins with the human U1A N-terminal RNA binding domain. Biochemistry 33:10076–10088, doi: 10.1021/bi00199a035.

65. Fan, D., S.R. Bajgiran, F.S. Samghabadi, C. Dutta, E. Gillett, P.J. Rossky, J.C. Conrad, A.B. Marciel, and C.F. Landes. 2023. Imaging heterogeneous 3D dynamics of individual solutes in a polyelectrolyte brush. Langmuir 39:8532–8539, doi: 10.1021/acs.langmuir.3c00868.

66. Goldsmith, R.H., and W.E. Moerner. 2010. Watching conformational- and photo-dynamics of single fluorescent proteins in solution. Nat. Chem. 2:179–186, doi: 10.1038/nchem.545.

