## Supporting Information for "DeepFusion3D: A Noise-Aware Multimodal Deep Learning Framework for Detection of Transitions between States in 3D Single-Particle Tracking"

[*]*Corresponding Author: cflandes@illinois.edu / mgruebel@illinois.edu*

### S1. Trajectory Windowing and Kinetic Extraction

Trajectories were segmented into 512-frame windows with no padding. The clean simulation pipeline used a stride of 32 frames, producing multiple overlapping windows per trajectory; all windows from a given trajectory remain within a single partition, so the effective number of independent trajectories governs generalization. The noise-augmented pipeline used a stride of 512 frames, producing non-overlapping windows (2–4 per trajectory given the sampled trajectory length of 1024–2048 frames), so that each window is statistically independent. Windows were retained only if they met regime-specific switching criteria (≥2 transitions for ND↔CD and fold↔unfold) and contained ≥1 interior transition to reduce boundary censoring. This window-retention criterion is distinct from the trajectory-generation observability constraint in the main text ($\lambda \cdot T\_win \geq 6$; Eq. 2), which governs rate resampling at simulation time rather than window retention after simulation. For the experimental Figure 5 analysis, the brush pipeline retains the 512-frame window (stride 512) consistent with training. The RNA MINFLUX pipeline uses a shorter 64-frame window (stride 64) to accommodate the significantly shorter raw-trajectory lengths after filtering (Section S7e); the model is applied with the same architecture and the dt_bin conditioning adjusted so each 64-frame window divides into 4 temporal bins (16 frames per bin).

For each retained window, frame-level state sequences were used to compute transition counts $n_{01}$ and $n_{10}$, state occupancies, and maximum-likelihood rate estimates:

$$\hat{k}_{01} = \frac{n_{01}}{T_0^{\text{out}}} \qquad \text{(Eq. S1)}$$

$$\hat{k}_{10} = \frac{n_{10}}{T_1^{\text{out}}} \qquad \text{(Eq. S2)}$$

where $T_0^{\text{out}}$ and $T_1^{\text{out}}$ denote outgoing residence time in each state (time spent in the source state at which a transition could occur). Mean dwell times were computed from contiguous state segments. All kinetic outputs were stored alongside ground-truth simulation parameters for validation and supervised learning.

#### S2. DeepFusion3D Architecture and Training Details

##### S2a. Network Architecture

DeepFusion3D infers time-resolved state and transition sequences from 3D SPT windows representing ND↔CD and fold↔unfold. Data were split at the trajectory level (train/val/test = 80/10/10) so all windows from one trajectory remain in a single partition. This split was applied identically to clean and noisy datasets.

Each window is encoded using two spatiotemporal inputs:

1. **Voxel occupancy tensor** of size $(T, B, B, B)$ (typically $T = 32$, $B = 16$), capturing volumetric exploration and confinement geometry.

2. **KDE-style projection tensor** of size $(T, 3, B, B)$ for XY/XZ/YZ, capturing planar anisotropy and directional bias.

The architecture uses two parallel encoders with late fusion. A 3D ConvNet embeds voxels (Conv3D–BN–ReLU blocks with strided downsampling and global pooling; channels 24→32→48). A 2D ConvNet embeds KDE projections after folding time and planes into channels (Conv2D–BN–ReLU with global pooling; channels 24→32→48). The two embeddings are concatenated and passed through an MLP (two fully connected layers with dropout) to form a shared latent representation.

Task-specific heads output per-bin state and per-bin transition probabilities for ND↔CD and fold↔unfold; only the head matching the window’s regime contributes to the loss. Transition prediction is conditioned on the time scale via $\log(1+1000\,dt_{\mathrm{bin}})$, where $dt_{\mathrm{bin}}$ is the temporal bin duration.

The noise-aware model extends the base architecture in three ways. First, it incorporates a $dt_{bin}$ conditioned bidirectional GRU (hidden size 128, 2 layers, dropout 0.2) along the temporal-bin axis $T$ to capture switching dynamics across bins. Second, it adds a gated MLP kinetic feature branch that integrates per-bin features computed from the measured coordinates, including $\log D_{\mathrm{eff}}$, $\log \mathrm{MSD}$, step-size variability, and lag-1 step autocorrelation, into the shared latent representation. Third, it includes an auxiliary regression head that predicts $\log_{10}(k_{\Sigma}\Delta t_{\mathrm{bin}})$. In contrast, the clean-trained baseline consists only of the convolutional backbone and task-specific heads, with no GRU, no kinetic feature branch, and no $dt_{\mathrm{bin}}$ conditioning, and therefore functions as a per-bin spatial classifier. This comparison isolates the contribution of temporal modeling and kinetic feature integration to robustness under realistic noise.

#### S2b. Training Procedure

Training data were stored across multiple compressed NPZ shards containing voxel/KDE tensors, per-bin state/transition labels, regime identifiers, and trajectory IDs. To enable scalable training, shards were unpacked into memory-mapped .npy arrays and streamed during optimization. All unique trajectory IDs were scanned across shards and split into train/val/test sets (80/10/10) at the trajectory level; windows were assigned to ND↔CD or fold↔unfold using regime labels.

Because transitions are sparse, training used weighted sampling to oversample windows containing events and balance ND↔CD/fold↔unfold. Task-specific positive-class weights were computed for transition bins to address class imbalance. The total loss combines: (i) state segmentation (BCE + Dice), (ii) transition detection (focal BCE + Dice) with temporally dilated transition targets to tolerate small timing offsets, and (iii) a state–transition consistency term supervising transitions derived from adjacent state changes.

The noise-aware model was trained for up to 120 epochs (patience = 20) using base learning rate $2 \times 10^{-4}$, weight decay $1 \times 10^{-4}$, cosine decay scheduling, 5-epoch linear warmup, and gradient clipping at 1.0. The GRU backbone used a learning rate scaled by 0.1 and task heads by 2.0 relative to the base rate. Loss weights were: state BCE 3.0, transition focal BCE 1.5, Dice 0.3, consistency 0.3, and exchange-scale regression 0.2. Label smoothing of 0.05 and total-variation regularization weight of 0.05 were applied. Decision thresholds were calibrated on the validation set: state threshold 0.35 and transition threshold 0.40 for ND↔CD, and state threshold 0.35 and transition threshold 0.35 for fold↔unfold, with a transition tolerance of ±1 bin during evaluation.

The clean-trained model was trained for up to 80 epochs (patience = 12) using base learning rate $1 \times 10^{-5}$, weight decay $5 \times 10^{-4}$, and gradient clipping at 1.0. Loss weights were: state BCE 1.0, transition focal BCE 4.0, Dice 0.5, and consistency 1.0, with transition label dilation of 1 bin and focal loss $\gamma = 2.0$. No label smoothing or exchange-scale regression head was used. Decision thresholds were calibrated at 0.45 for both state and transition outputs in both cases. Both models were implemented in PyTorch and trained on a CUDA-enabled GPU.

Differences in learning rate, epochs, and loss weights between the two models reflect distinct dataset structures and architectural capacities rather than differential tuning effort. The higher transition loss weight in the clean model (4.0 vs 1.5) compensates for the absence of a GRU, which otherwise provides temporal context for boundary detection.

#### S3. Clean Baseline Performance

##### S3a. Dwell-Time Recovery on Noise-Free Trajectories

The clean-trained model was evaluated on noise-free ND↔CD and fold↔unfold trajectories. Dataset-level accuracy was computed as:

$$\text{Accuracy} = \frac{\sum_{\text{windows}} \sum_{t=1}^{T} \mathbf{1} \left( s_t^{\text{GT}} = s_t^{\text{Pred}} \right)}{\sum_{\text{windows}} T} \qquad \text{(Eq. S3)}$$

yielding 74% accuracy for ND↔CD and 68% for fold↔unfold.

To assess kinetic recovery, dwell-time survival curves were computed from ground-truth and predicted state sequences. Boundary-censored runs were excluded (censor-aware estimates are in Section S4). For a first-order two-state process:

$$N(t) = N_0 e^{-kt} \qquad \text{(Eq. S4)}$$

$$k = \frac{1}{\langle \tau \rangle} \qquad \text{(Eq. S5)}$$

Ground-truth dwell-time distributions were close to ideal single-exponential behavior ($R^2 \approx 0.99$). For ND↔CD, the true rates were $k_{\text{GT}} = 13\ s^{-1}\ for\ ND \rightarrow CD\ (R^2_{\text{GT}} = 0.99)\ and\ k_{\text{GT}} = 13\ s^{-1}$ for CD→ND ($R^2_{\text{GT}} = 0.99), whereas$ the clean-trained model predicted $k_{\text{pred}} = 9\ s^{-1}$ ($R^2_{\text{pred}} = 0.84$) and $k_{\text{pred}} = 9\ s^{-1}$ ($R^2_{\text{pred}} = 0.83$), corresponding to rate underestimation of 31% and 31%, respectively. For fold↔unfold, the true rates were $k_{\text{GT}} = 15\ s^{-1}\ for\ Unfold \rightarrow Fold\ and\ 16\ s^{-1}\ for\ Fold \rightarrow Unfold$ ($R^2_{\text{GT}} = 0.99$), while the model predicted $k_{\text{pred}} = 10\ s^{-1}\ for\ Unfold \rightarrow Fold$ ($R^2_{\text{pred}} = 0.72$) and $k_{\text{pred}} = 10\ s^{-1}$ for Fold→Unfold ($R^2_{\text{pred}} = 0.70$), corresponding to underestimation of 33% and 38%. The corresponding survival curves are shown in Figure S1.

#### S3b. Temporal Resolution Limit

Underestimation increases when dwell times approach the bin width. Short segments are absorbed into neighboring bins, increasing $\langle\tau\rangle$and reducing inferred rates:

$$k_{\text{pred}} = \frac{1}{\langle\tau_{\text{pred}}\rangle} \qquad \text{(Eq. S6)}$$

This discretization limit is intrinsic to temporal binning and persists regardless of noise. Its comparable magnitude under noisy conditions supports the conclusion that blur and localization scatter do not add systematic bias beyond this floor.

#### S4. Censor-Aware Dwell-Time Analysis

Window boundaries can truncate dwells (left/right censoring). In addition to uncensored analysis, we computed censor-aware exponential MLE:

$$k = \frac{n_{\text{ended}}}{\sum_i \tau_i} \qquad \text{(Eq. S7)}$$

where $n_{\text{ended}}$ is the number of dwells that end in an observed transition within the window and $\sum_i \tau_i$ includes censored partial durations. Censor-aware estimates were consistent with uncensored trends in both clean and noisy tiers and did not change conclusions.

#### S5. Motional Narrowing of $D_{\text{eff}}$ in Noise-Free Simulations

Figure S2 shows $D_{\text{eff}}$ versus $\log_{10}((k_{01} + k_{10})\Delta t_{\text{bin}})$ for noise-free ground-truth trajectories generated from the noise-aware simulation pipeline (Table S1 parameters) with motion blur and localization noise disabled in ND↔CD and fold↔unfold ($n = 2{,}000$ windows per case). This should be distinguished from the noisy overlays in Figure S4, where $D_{\text{eff}}$ is computed from trajectories that include motion blur and localization uncertainty. In Figure S4, the displacement of the density cloud away from the dashed lines marking the true input diffusivities is expected from the measurement model; the directional nature of these noise-induced biases and their implications for correcting $D_{eff}$ toward true state diffusivities are discussed in the main text. The close agreement between model predictions and the black ground-truth cloud in Figure S4 reflects the fact that both are evaluated on the same noisy coordinates.

By contrast, Figure S2 isolates a separate deterministic effect that arises even in the absence of measurement noise. In the slow-exchange regime, $D_{\mathrm{eff}}$ clusters near the true state diffusivities (with $D_0$ shared across both regimes: $D_0 = 8.0\ \mu m^2 \mathrm{s}^{-1}$ and $D_1 = 0.5\ \mu m^2 \mathrm{s}^{-1}$ for ND↔CD; $D_1 = 2.0\ \mu m^2 \mathrm{s}^{-1}$ for fold↔unfold), because most bins are dominated by a single state. As exchange accelerates, increasing within-bin mixing shifts the high-$D_{\mathrm{eff}}$ population downward and the low-$D_{\mathrm{eff}}$ population upward, causing convergence toward an occupancy-weighted mean. This narrowing is a consequence of temporal discretization alone, analogous to exchange narrowing in NMR, where rapid interconversion relative to the observation timescale yields population-averaged rather than state-resolved observables.

The effect is more pronounced in ND↔CD than in fold↔unfold because the diffusivity contrast is larger ($8.0/0.5 = 16\ \times$ versus $8.0/2.0 = 4\ \times$). The larger separation between state diffusivities creates a wider dynamic range over which narrowing can be observed. Because the magnitude of this effect scales systematically with $\log_{10}(k_{\Sigma}\Delta t_{\mathrm{bin}})$, and the model predicts this quantity as a continuous output, the inferred exchange scale could in principle be used to interpret or correct measured $D_{\mathrm{eff}}$ in intermediate- and fast-exchange regimes where state-specific diffusivities are no longer directly resolved.

#### S6. Individual Ground-Truth and Predicted Kinetic–Diffusive Distributions

Figure S3 shows ground-truth and noise-aware predicted $D_{\mathrm{eff}}$ distributions plotted separately for ND↔CD and fold↔unfold under noisy conditions, corresponding to the overlays in Figure S4.

### S7. Experimental Details

#### S7a. Polymer Brush

Polymer brush trajectories ($n = 1318$, $\Delta t = 0.03$ s = 30 ms) were obtained from Fan et al. (1).

#### S7b. RNA in Glycerol — Materials

Human U1 snRNA Stem–Loop 2 (SL2) (2), labeled with LD655 and HPLC purified, was purchased from IDT DNA Technologies (Coralville, IA, USA). Spectroscopy-grade glycerol was obtained from Thermo Scientific Chemicals (Waltham, MA, USA). Schott D 263® M glass 1.5H coverslips were purchased from Thorlabs Inc. (Newton, NJ, USA). Trolox was obtained from Sigma-Aldrich (Burlington, MA, USA). Carboxylate-functionalized 150 nm gold beads were purchased from BBI Solutions (Crumlin, UK). Phosphate-buffered saline (PBS) was obtained from Corning Inc. (Corning, NY, USA), and 0.12 mm-deep, 9 mm-diameter SecureSeal™ imaging spacers were purchased from Grace Bio Labs (Bend, OR, USA). All MINFLUX measurements were performed on a commercial MINFLUX microscope (Abberior Instruments GmbH, Göttingen, Germany).

#### S7c. RNA in Glycerol — Sample Preparation

SL2 RNA was diluted to a final concentration of 400 pM in a 98:1:1 (v/v/v) glycerol/ethanol/water mixture containing 1 mM Trolox as a triplet quencher. Glycerol was deoxygenated by nitrogen sparging prior to mixing. To ensure accurate volumetric ratios, the glycerol mass was determined gravimetrically using a standard density of 1.26 g $cm^{-3}$. The final solution was heat-shocked at 90 °C for 3 min, briefly vortexed to ensure homogeneous mixing, then placed on ice for 5 min to promote RNA refolding. Glass coverslips were cleaned with isopropyl alcohol, flamed, and coated with fiducial 150 nm gold beads. Excess beads were removed by rinsing with PBS, and the coverslips were air-dried. Samples were assembled between a glass slide and the bead-coated coverslip using SecureSeal™ spacers and sealed with clear nail polish to minimize oxygen ingress.

##### S7d. RNA in Glycerol — MINFLUX Tracking

Imaging was performed using a 2D MINFLUX tracking sequence with a targeted coordinate pattern (TCP) $L$-size of 150 nm and a dwell time of 100 μs. Sequence damping was set to 0. All measurements were acquired at a focal plane positioned 2 μm above the coverslip to avoid contributions from surface-bound RNA. Sample temperature was maintained at $22 \pm 0.5\ °C$ using an environmental chamber throughout the experiment. The 640 nm excitation laser was set to 8% power for the initial iteration. Each tracking measurement was performed within a 10.2 $μm^2$ region of interest and allowed to continue for 10 min before moving to the next region.

##### S7e. Trajectory Filtering

Raw trajectories from both systems were processed using a custom MATLAB pipeline that (i) removed leading and trailing zero rows, (ii) linearly interpolated short detection gaps up to a specified maximum consecutive-frame tolerance, (iii) split trajectories at gaps exceeding this tolerance, and (iv) retained only sub-trajectories of at least 32 frames. For the RNA system, this minimum ensures sufficient step displacements to contribute to the pooled MSD-vs-Δt D estimation (Eq. S8), where step displacements are pooled across trajectories per state. For the brush system, within-state D is extracted per-trajectory (Eq. S9), so the 32-frame minimum here primarily preserves trajectories for state-count statistics; brush trajectories that do not reach the DeepFusion3D 512-frame inference window produce no state assignment and no per-trajectory D. Frame indices were recalculated from timestamps according to $\text{frame} = \text{round}\left(\frac{t}{\Delta t}\right) + 1$.

#### S7f. Per-state transition rates and diffusion coefficients

Following per-window state assignment, each trajectory was decomposed into contiguous dwells in state 0 and state 1 (state 0 = folded and state 1 = unfolded for the RNA hairpin; state 0 = ND and state 1 = CD for the polymer brush). Transition rates $k_{01}$ and $k_{10}$ were computed per trajectory as the inverse of the mean dwell time in the corresponding state, weighted by the window duration $(win\_len \times dt\_frame)$. Trajectories that produced insufficient transitions in a given direction (fewer than two dwells) were excluded from the rate estimate for that direction; the reported n reflects the number of trajectories contributing to each rate distribution.

Within-state diffusion coefficients were extracted separately for each state, by MSD-vs-$\Delta t$ linear regression on step displacements pooled across trajectories for the RNA hairpin and by the time-weighted estimator (Eq. S9) per trajectory for the polymer brush; the MSD model is:

$$\langle \Delta r^2(\Delta t) \rangle = 2 \cdot n\_dim \cdot D \cdot \Delta t + 2 \cdot n\_dim \cdot \sigma\_loc^2 \qquad \text{(Eq. S8)}$$

where D is recovered from the slope and the intercept absorbs the MINFLUX localization noise $\sigma_{loc}$. For the RNA hairpin, within-state step displacements were binned into super-steps and pooled for each state, the MSD was fit by linear least-squares regression against lag time over $\Delta t \geq 0.89$ ms, and D was extracted from the slope; the uncertainty in each pooled D was estimated by bootstrap resampling. This formulation is essential for MINFLUX trajectories where the per-step time interval $\Delta t$ is highly irregular (nominal $\Delta t$ = 0.178 ms for the RNA hairpin) , the fixed-$\Delta t$ single-step estimator over-weights short intervals where localization noise dominates, whereas the slope of MSD versus $\Delta t$ cleanly separates the underlying diffusion from the noise-floor contribution. For the polymer-brush system (regular $\Delta t$ = 30 ms), where the MSD-vs-$\Delta t$ fit is undetermined because $\Delta t$ does not vary, the equivalent time-weighted pooled formula *(Eq. S9)* $D = \frac{\Sigma(\Delta r^2)}{2 \cdot n_{dim} \cdot \Sigma(\Delta t)}$ was used. For the polymer brush, per-trajectory D estimates were included in the distributions shown in Figure 5 when the fit produced a physically meaningful (positive) diffusion coefficient with sufficient bin coverage ($\geq 3$ successful $\Delta t$ bins per state with $\geq 3$ step displacements each); the reported n counts in Figure 5 reflect the trajectories meeting this criterion. The reported means in the manuscript ($D_{Folded}$ = 0.45 $\mu m^2\ s^{-1}$, $D_{Unfolded}$ = 0.20 $\mu m^2\ s^{-1}$, $D_{ND}$ = 21.5 $\mu m^2\ s^{-1}$, $D_{CD}$ = 11.3 $\mu m^2\ s^{-1}$) are computed over these per-trajectory D values for the polymer brush; for the RNA hairpin, the reported values are the means of the bootstrap distributions of the pooled D, with bootstrap SDs of ±0.04 $\mu m^2\ s^{-1}$ (folded) and ±0.02 $\mu m^2\ s^{-1}$ (unfolded).

#### Supporting Figures

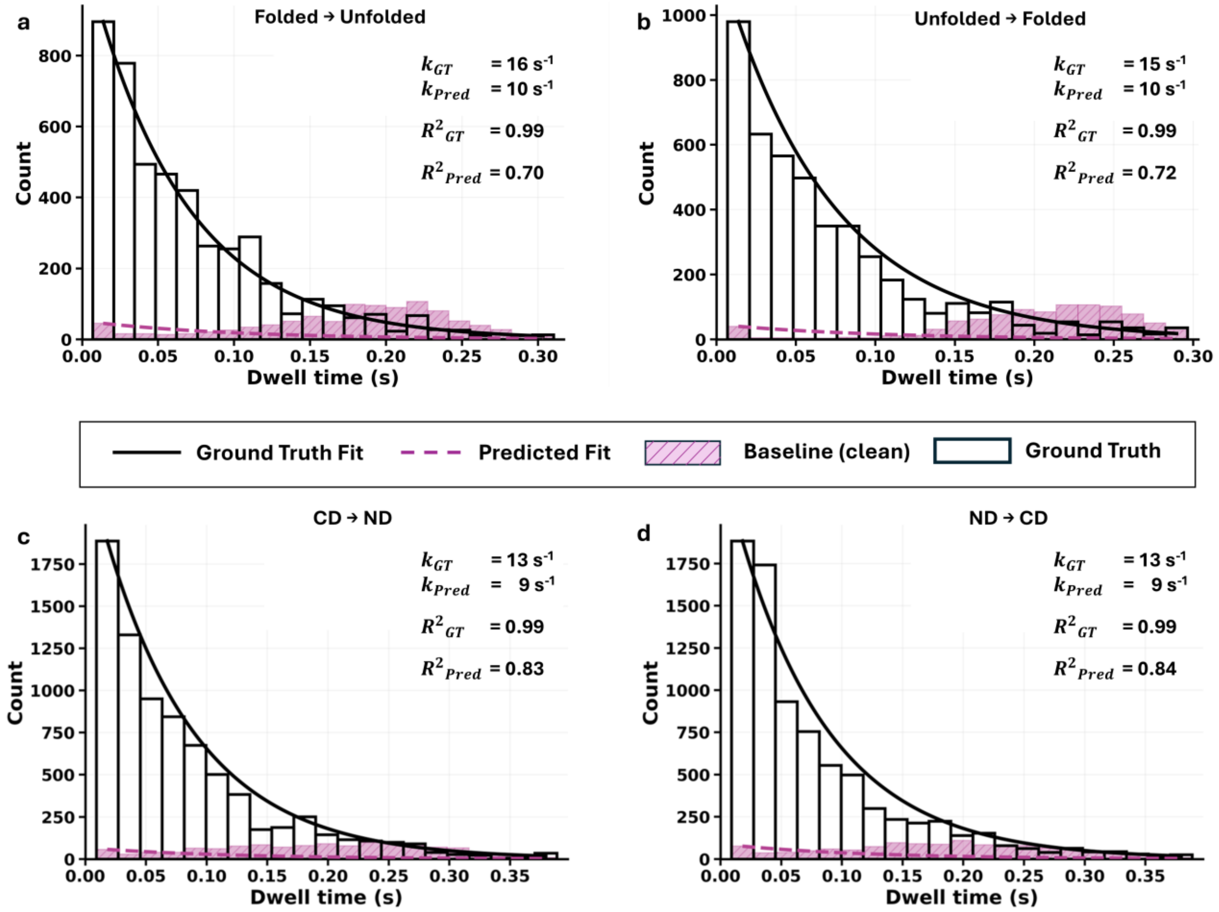



**Figure S1. Dwell-time survival analysis for the clean-trained model evaluated on noise-free fold↔unfold and ND↔CD trajectories.**

Open bars represent the empirical dwell-time distributions, the solid black curves show exponential fits to the ground-truth survival, and the dashed pink curves show exponential fits to the model-predicted survival. Across all four transition directions, the clean-trained model systematically underestimates the ground-truth rates, indicating that a spatially driven clean baseline has limited temporal resolution for resolving short dwells and rapid switching in the absence of the temporally aware recurrent architecture.

(a) Fold→Unfold: $k_{\mathrm{GT}} = 16\ s^{-1}$ ($R^2_{\mathrm{GT}} = 0.99$); $k_{\mathrm{Pred}} = 10\ s^{-1}$ ($R^2_{\mathrm{Pred}} = 0.70$).

(b) Unfold→Fold: $k_{\mathrm{GT}} = 15\ s^{-1}$ ($R^2_{\mathrm{GT}} = 0.99$); $k_{\mathrm{Pred}} = 10\ s^{-1}$ ($R^2_{\mathrm{Pred}} = 0.72$).

(c) CD→ND: $k_{\mathrm{GT}} = 13\ s^{-1}$ ($R^2_{\mathrm{GT}} = 0.99$); $k_{\mathrm{Pred}} = 9\ s^{-1}$ ($R^2_{\mathrm{Pred}} = 0.83$).

(d) ND→CD: $k_{\mathrm{GT}} = 13\ s^{-1}$ ($R^2_{\mathrm{GT}} = 0.99$); $k_{\mathrm{Pred}} = 9\ s^{-1}$ ($R^2_{\mathrm{Pred}} = 0.84$).

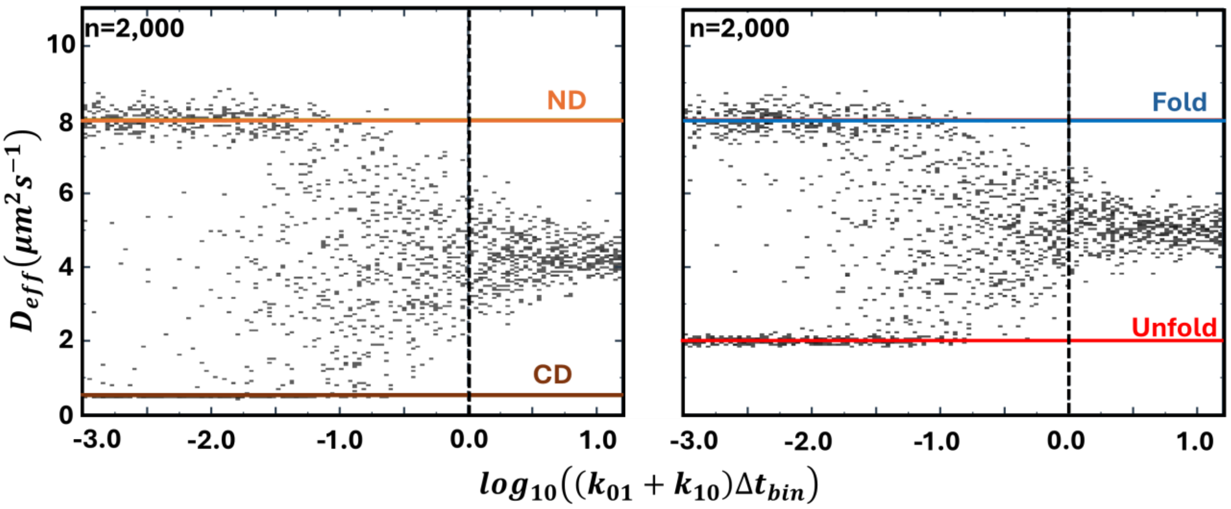



**Figure S2. Each point represents the effective diffusion coefficient, $D_{\mathrm{eff}}$, measured from a single trajectory window and plotted against the dimensionless exchange scale $\log_{10}((k_{01} + k_{10})\Delta t_{\mathrm{bin}})$.** Horizontal lines indicate the true state diffusivities: $D_0 = 8.0 \mu m^2 s^{-1}$ (dark yellow, ND state; blue, Fold state) and $D_1 = 0.5 \mu m^2 s^{-1}$(brown, CD state) and $D_1 = 2.0\ \mu m^2 s^{-1}$(red, Unfold state). The vertical dashed line at $x = 0$marks the approximate boundary between slow exchange (left) and fast exchange (right) relative to the temporal bin width. $n = 2,000$windows were analyzed per case. These simulations use fixed $D_0$ and $D_1$

(matching the noise-aware training parameters in Table S1) but with motion blur and localization noise removed, to isolate the deterministic motional-narrowing effect.

In the slow-exchange regime, $D_{\text{eff}}$ clusters near the true state diffusivities because most temporal bins are dominated by a single state. As exchange rates accelerate, increasing within-bin mixing drives the high-$D_{\text{eff}}$ population downward and the low-$D_{\text{eff}}$ population upward, causing both to converge toward an occupancy-weighted average. This deterministic narrowing arises solely from temporal discretization, even in the absence of measurement noise, and is analogous to exchange narrowing in NMR. Because the extent of narrowing scales systematically with $\log_{10}(k_{\Sigma}\Delta t_{\text{bin}})$, the predicted exchange scale provides a physically meaningful quantity for correcting measured $D_{\text{eff}}$ when estimating underlying state diffusivities in intermediate- and fast-exchange regimes.

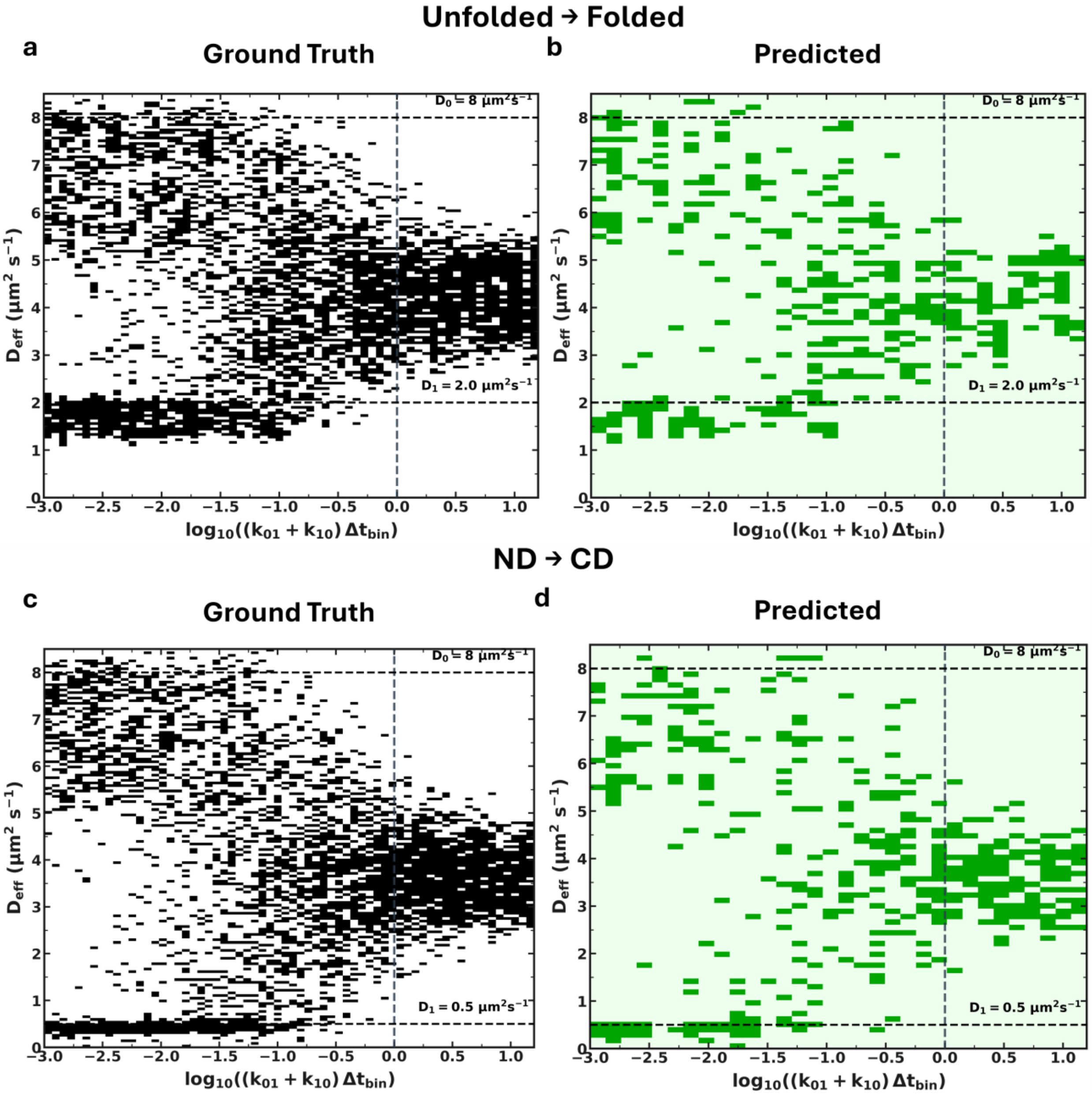


**Figure S3. Ground-truth and predicted kinetic–diffusive distributions for ND↔CD and fold↔unfold. Each panel shows $\boldsymbol{D}_{\mathbf{eff}}$($\boldsymbol{\mu}\mathbf{m^2\ s^{-1}}$) versus $\mathbf{log_{10}}((\boldsymbol{k}_{\mathbf{01}} + \boldsymbol{k}_{\mathbf{10}})\boldsymbol{\Delta t}_{\mathbf{bin}})$.** Horizontal lines indicate the true input diffusivities, $D_0 = 8.0 \mu m^2\ s^{-1}$ and $D_1 = 0.5 \mu m^2\ s^{-1}$ for ND↔CD; for fold↔unfold $D_0 = 8.0 \mu m^2\ s^{-1}$ and $D_1 = 2.0 \mu m^2\ s^{-1}$**.** The vertical dashed line marks the transition from slow exchange (left) to fast exchange (right). Color intensity indicates local point density. Top: fold↔unfold ground truth (black) and model predictions (green). At slow exchange, two density bands appear near the unfold and fold diffusivity levels; these merge through intermediate exchange and collapse toward an occupancy-weighted mean in the fast-exchange regime. The model recovers this full kinetic structure. Bottom: ND↔CD ground truth (black) and model predictions (green). Because the diffusivity contrast is larger (16× versus 4× in fold↔unfold), the slow-exchange bands are more separated, and the fast-exchange collapse is more pronounced. These trends are also accurately reproduced by the model.

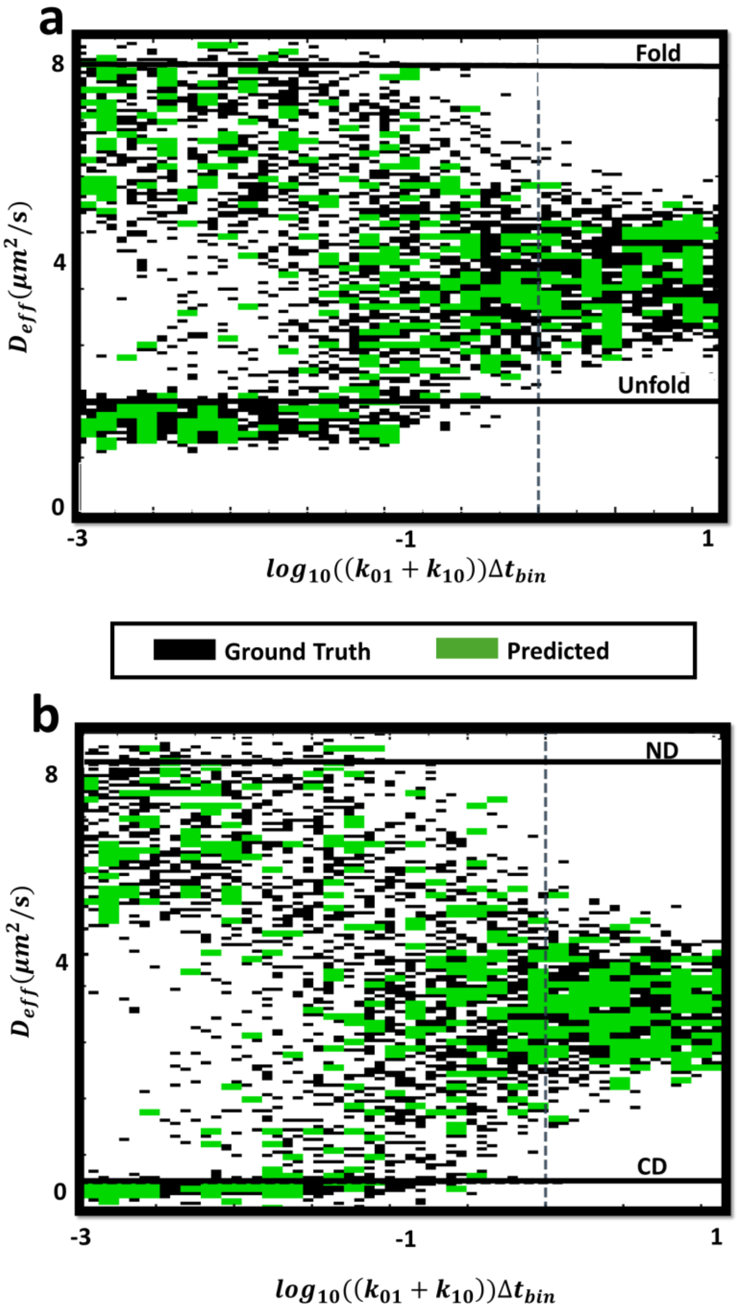


**Figure S4. DeepFusion3D predictions closely match the ground-truth joint kinetic–diffusive distribution in fold↔unfold and ND↔CD under realistic measurement noise.** (a) fold↔unfold system: 2D density maps show the joint distribution of the dimensionless exchange-rate scale $log_{10}((k_{01}+k_{10})\Delta t_{bin})$ and the effective diffusion coefficient $D_{eff}(\mu m^2 s^{-1})$ computed from noisy trajectories. Ground truth is shown in black, model predictions in green. The vertical dashed line marks where the exchange rate equals the bin width, separating the slow- and fast-exchange regimes. Horizontal solid lines mark the true diffusion coefficients of the Folded ($D_0$ = 8.0 $\mu m^2\ s^{-1}$) and Unfolded ($D_1$ = 2.0 $\mu m^2\ s^{-1}$) states. The observed cloud lies between these reference lines rather than at them because $D_{eff}$ computed from noisy trajectories is systematically biased. Motion blur suppresses apparent displacements in the fast-diffusing Folded state, pulling $D_{eff}$ downward from $D_0$, while localization noise inflates apparent displacements in the slow Unfolded state, pushing $D_{eff}$ upward from $D_1$. Model predictions remain co-localized with the noise-biased ground truth across the full switching range. (b) ND↔CD system: Same plotting scheme as (a). Horizontal solid lines mark the true diffusion coefficients of the ND ($D_0$ = 8.0 $\mu m^2\ s^{-1}$) and CD states ($D_1$ = 0.5 $\mu m^2\ s^{-1}$). The same noise-induced compression of the $D_{eff}$ distribution is observed: motion blur pulls the ND-state $D_{eff}$ downward from 8.0 $\mu m^2\ s^{-1}$ and localization noise pushes the CD-state $D_{eff}$ upward from 0.5 $\mu m^2\ s^{-1}$. Predicted and ground-truth densities remain co-localized across the full switching range, including rapid-interconversion regimes where the two states become less separable due to within-bin averaging, confirming that DeepFusion3D recovers the correct physical distribution under experimental measurement conditions.

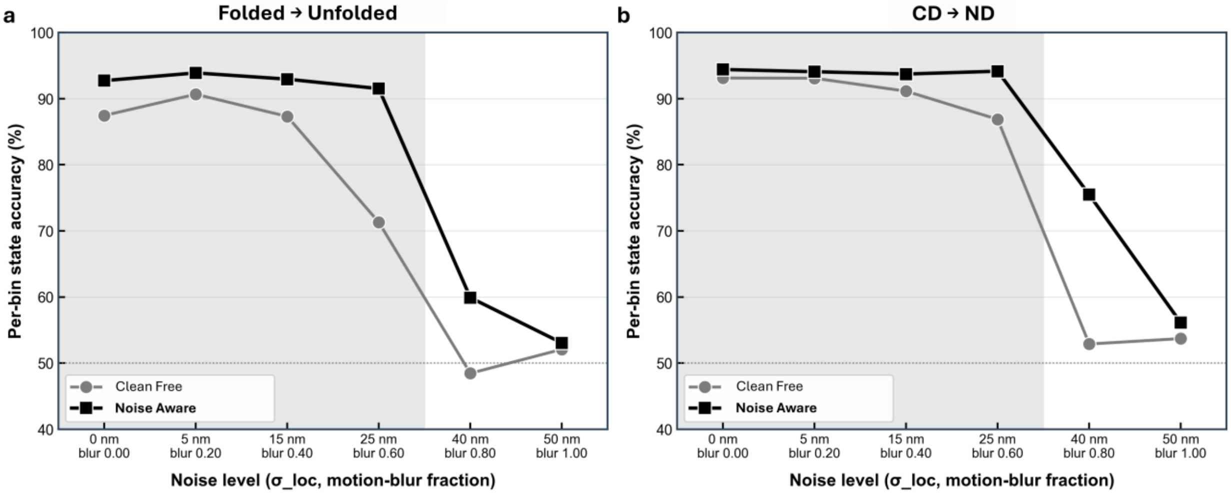


**Figure S5. Per-bin state classification accuracy as a function of measurement noise for two representative transition directions**: (a) Folded→Unfolded (fold↔unfold regime) and (b) CD→ND (ND↔CD regime). Each curve traces mean per-bin state accuracy as noise increases along the horizontal axis, which couples localization precision (σ_loc = 0, 5, 15, 25, 40, and 50 nm) with motion-blur fraction (0.00–1.00). Two models are compared: the Noise-Aware model (black squares), and the Clean-Free model (grey circles), trained only on noisy trajectories with no noise-free tier in its training set. The shaded region marks the lower-noise tiers (through σ_loc ≈ 25 nm, blur 0.60); the dotted line at 50% denotes chance-level accuracy. The Noise-Aware model maintains ≈91–94% accuracy through σ_loc = 25 nm (blur 0.60) in both directions, whereas the Clean-Free model is lower and degrades earlier, falling to ≈71% (Folded→Unfolded) and ≈87% (CD→ND) at 25 nm. At σ_loc = 40 nm, the Noise-Aware model drops to ≈60% (Folded→Unfolded) and ≈75% (CD→ND), while the Clean-Free model is near chance (≈48–53%); both approach chance (≈52–56%) at 50 nm. This illustrates the noise level beyond which per-bin state assignment becomes unreliable for each transition type.

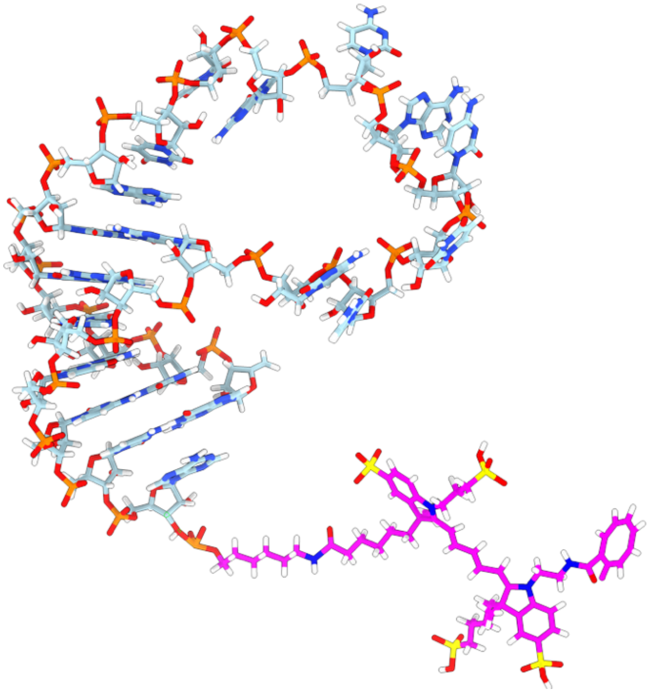

**Figure S6. Structure of the LD655-labeled human U1 snRNA Stem-Loop 2 (SL2) used in MINFLUX tracking experiments.** The SL2 RNA hairpin (light blue/red/orange stick representation, PDB: 4PKD (3)) is shown conjugated to the LD655 fluorescent dye (magenta). The hairpin adopts a stem-loop secondary structure with a double-stranded stem region and a terminal loop. Conformational switching between folded (compact, more diffusive) and unfolded (extended, less diffusive) states of this hairpin provides the two-state kinetic system probed by DeepFusion3D.

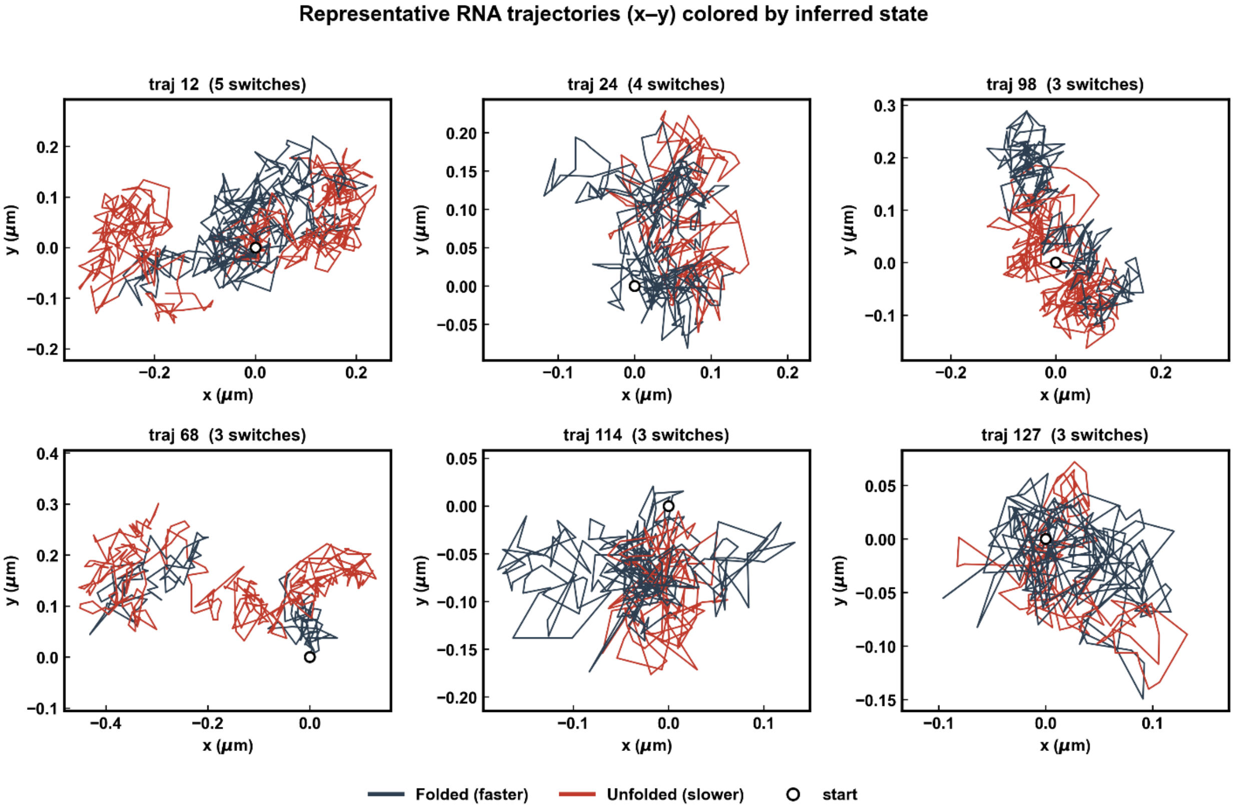


**Figure S7. Representative RNA hairpin trajectories colored by inferred conformational state.** x–y spatial tracks for six representative single-molecule MINFLUX trajectories from the glycerol RNA dataset, each centered at its starting position (white circle) and colored by the state inferred by DeepFusion3D - Folded (faster, higher D) in blue and Unfolded (slower) in red. Color transitions along a path mark inferred folding/unfolding events; the number of state switches is indicated above each panel. These examples illustrate the per-trajectory conformational switching that underlies the rate and diffusion estimates in Figure 5.

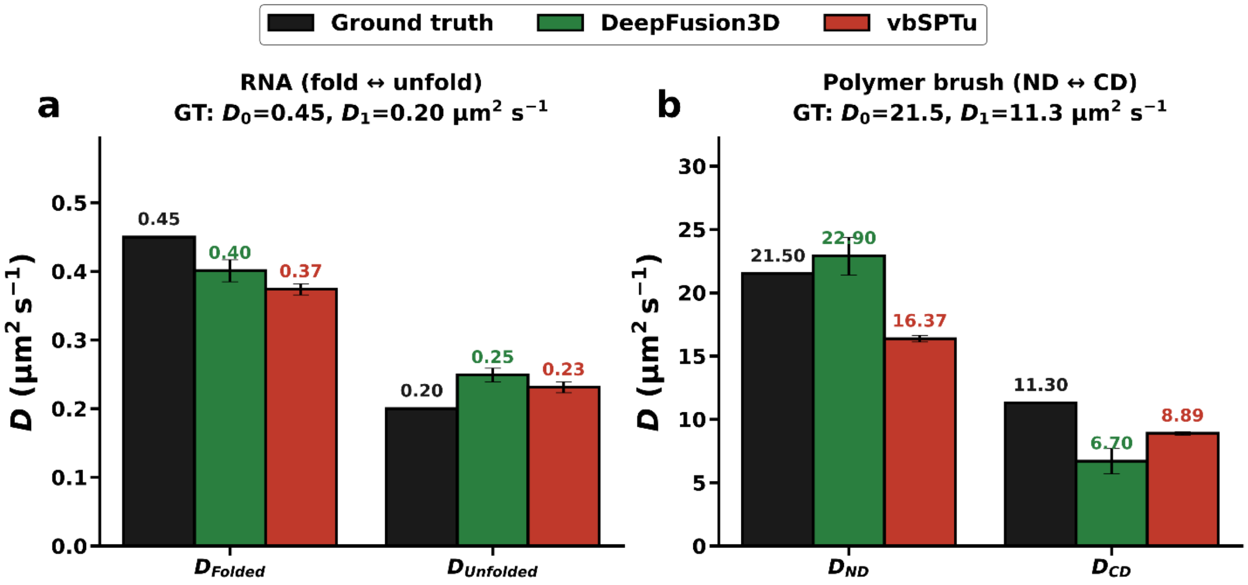


**Figure S8. DeepFusion3D and vbSPTu (4) recover comparable per-state diffusivities on simulated data matched to Figure 5 experimental conditions.** (a) RNA regime ($D_0$ = 0.45, $D_1$ = 0.20 $\mu m^2\ s^{-1}$): both methods converge on nearly the same $D$ separation (DeepFusion3D 0.40 / 0.25; vbSPTu 0.374 / 0.231 $\mu m^2\ s^{-1}$). (b) Polymer-brush regime ($D_0$ = 21.5, $D_1$ = 11.3 $\mu m^2\ s^{-1}$): the two methods show complementary biases, DeepFusion3D is more accurate on $D_{ND}$ (22.9 vs 21.5), vbSPTu on $D_{CD}$ (8.9 vs 11.3). n = 50 trajectories per regime; error bars are bootstrap standard errors (n = 100 bootstraps for vbSPTu). vbSPTu’s independent $\sigma_{loc}$ estimates (20 nm RNA, 40 nm brush) matched the simulated values.

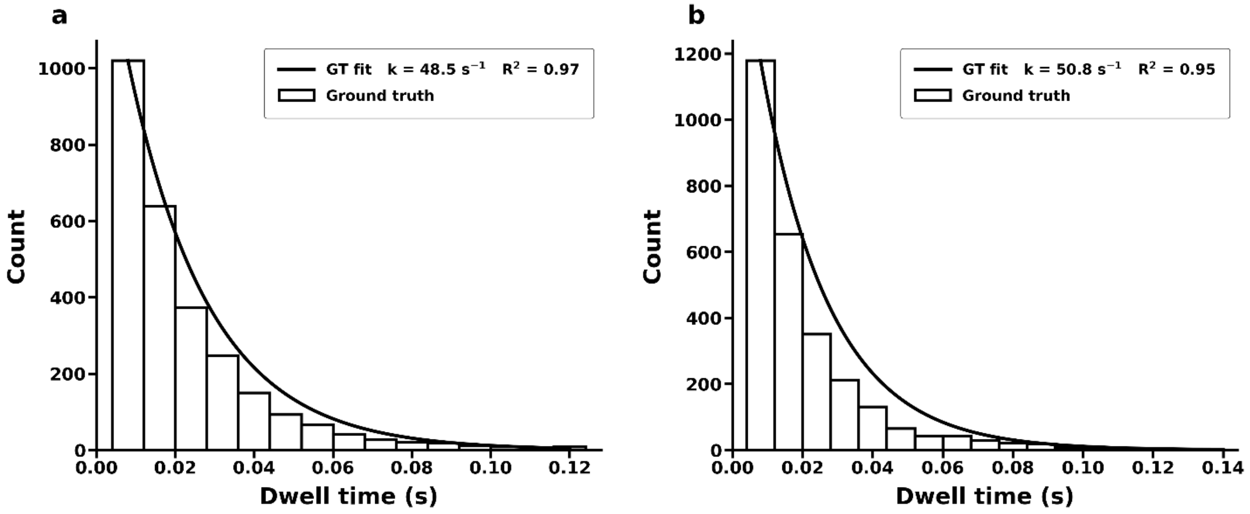


**Figure S9. Ground-truth dwell-time distributions for the ND↔CD process at a brush-experiment-adjacent diffusivity contrast ($D_0$ = 32, $D_1$ = 14 $\mu m^2\ s^{-1}$) — above the training range ($D_0$ = 8, $D_1$ = 0.5 $\mu m^2\ s^{-1}$) but closer to the Fan et al.** (1) measurement regime - are cleanly single-exponential. Noise-aware adsorption simulation; $dt_{bin}$ = 8 ms; completed interior dwells only; first-order exponential fits by log-survival slope. (a) ND → CD, $k_{GT}$ = 48.5 $s^{-1}$, $R^2$ = 0.97. (b) CD → ND, $k_{GT}$ = 50.8 $s^{-1}$, $R^2$ = 0.95. On this noise-aware set the DeepFusion3D ND↔CD state head classifies every window as a single state ($k_{Pred}$ undefined), so only the ground-truth distribution and fit are plotted.

**Table S1. Noise-augmented simulation parameters.**

| ***Parameter*** | ***Symbol*** | ***Value / Range*** | ***Sampling*** | ***Notes*** |
| --- | --- | --- | --- | --- |
| *$D_0$ (ND/fold)* | $D_0$ | 8.0 $\mu m^2$ $s^{-1}$ | Fixed | ND↔CD and fold↔unfold |
| *$D_1$ (CD)* | $D_1$ | 0.5 $\mu m^2$ $s^{-1}$ | Fixed | ND↔CD |
| *$D_1$ (unfold)* | $D_1$ | 2.0 $\mu m^2$ $s^{-1}$ | Fixed | fold↔unfold |
| *Diffusivity contrast* | f | 4 (fold↔unfold), 16 (ND↔CD) | Fixed | f = D_high/D_low; computed from the fixed $D_0$ and $D_1$ above |
| *Localization precision* | $\sigma_{loc}$ | 1–50 nm | Log-uniform | Per coordinate, isotropic; 20% of trajectories simulated noise-free (σ_loc = 0, no blur) |
| *Blur fraction* | $f_{blur}$ | 0.6–1.0 | Uniform | Fraction of frame duration averaged |
| *Sub-steps per frame* | $N_{sub}$ | 20 | Fixed | Approximates continuous diffusion |

**Supporting References:**


1. Fan, D., S.R. Bajgiran, F.S. Samghabadi, C. Dutta, E. Gillett, P.J. Rossky, J.C. Conrad, A.B. Marciel, and C.F. Landes. 2023. Imaging heterogeneous 3D dynamics of individual solutes in a polyelectrolyte brush. Langmuir 39:8532–8539, doi: 10.1021/acs.langmuir.3c00868.

2. Hall, K.B. 1994. Interaction of RNA hairpins with the human U1A N-terminal RNA binding domain. Biochemistry 33:10076–10088, doi: 10.1021/bi00199a035.

3. Kondo, Y., C. Oubridge, A.-M.M. van Roon, and K. Nagai. 2015. Crystal structure of human U1 snRNP, a small nuclear ribonucleoprotein particle, reveals the mechanism of 5′ splice site recognition. eLife 4:e04986, doi: 10.7554/eLife.04986.

4. Lindén, M., and J. Elf. 2018. Variational algorithms for analyzing noisy multistate diffusion trajectories. Biophys. J. 115:276–282, doi: 10.1016/j.bpj.2018.05.027.
